# Molecular Single-vesicle Analysis and Integrated Characterization (MOSAIC) as a versatile imaging platform

**DOI:** 10.64898/2026.12.17.774808

**Authors:** Hannah Weissinger, Elisabeth Asta Sørensen, Bo Have Brøchner, Laura Sams, Nicolas Rehnberg Larsen, Ping Song, Madhusudhan Reddy Bobbili, Jørgen Kjems, Mette Galsgaard Malle

## Abstract

Liposomes and lipid-nanoparticles can deliver drugs and serve as tools for biological research. Extracellular vesicles (EVs), which are naturally occurring lipid-base particles, are also being investigated for drug delivery and can additionally serve as biomarkers. A thorough understanding of vesicle properties is crucial for improving their formulation and synthesis or for disentangling their biological and targeting effects. Nevertheless, most characterization methods use bulk measurements and therefore overlook differences between individual vesicles. Here, we introduce **Mo**lecular **S**ingle-vesicle **A**nalysis and **I**ntegrated **C**haracterization (MOSAIC) as a multidimensional imaging platform. By describing sample preparation steps suitable for a wide range of nanoparticles, it allows for their direct comparison. MOSAIC combines a range of underlying image analysis protocols to provide an integrated open-source data analysis tool. The software combines ease of use with accessibility of the underlying code, allowing researchers to observe the data processing steps. The three imaging modes are: detection of single-vesicle colocalization, such as the presence of markers on EVs; temporal colocalization, to detect e.g. interactions, kinetics, or pore formation and single-vesicle tracking and diffusion, to analyze spatiotemporal behavior of nanoparticles in live cells. MOSAIC will enable researchers across fields to adopt single-vesicle imaging methods essential for characterizing the inherent heterogeneity of biological and synthetic nanoparticles.

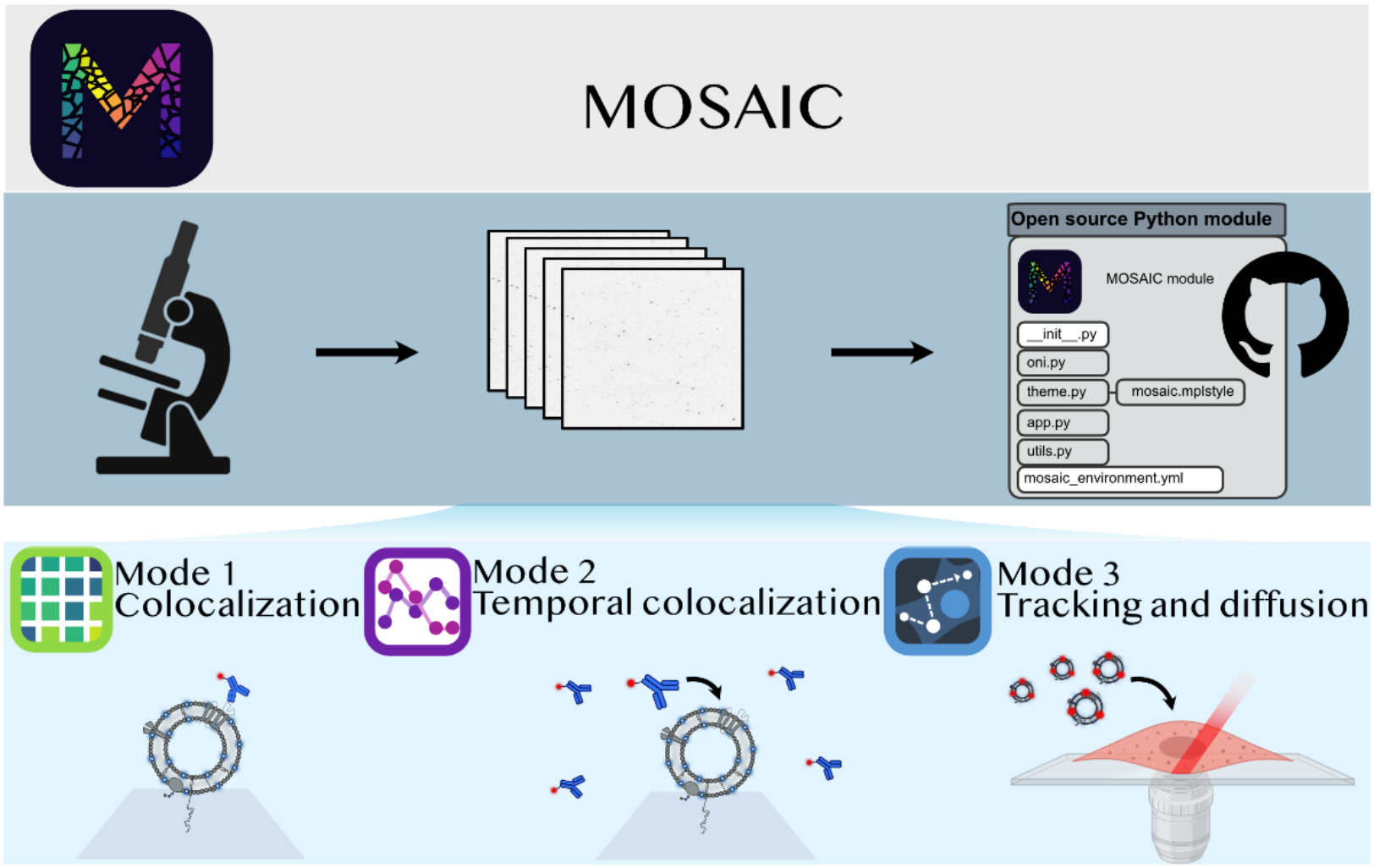

## Introduction

Nanoparticles such as lipid nanoparticles (LNPs), liposomes, and extracellular vesicles (EVs) have a range of applications in research and medicine. LNPs gained attention as drug delivery vehicles, including through their use in COVID -19 vaccines^1^. Liposomes can also deliver drugs and serve as model systems in research^2-5^2. EVs are being investigated as diagnostic markers and engineered EVs are explored as drug delivery vehicles^6-8^. Beyond lipid-based particles, nucleic acid scaffolds and other synthetic nanoparticles can deliver drugs^9-11^.

To obtain approval for testing in a clinical setting, nanoparticles must undergo documented quality control, emphasizing the need for robust characterization of the vesicles^12^. Standard characterization methods for nanoparticles often rely on bulk measurements, which mask heterogeneity and fail to reveal rare events. This is a limitation for all nanoparticles, but is especially critical for EVs, as they are naturally a very heterogeneous group of vesicles^13^.

In contrast, single-vesicle methods identify subpopulations and reveal co-localization of EV markers. Although several single-vesicle imaging approaches have been reported^14-20^, their broader applicability remains limited. They often require specialized equipment, extensive sample preparation, and user expertise. These factors all restrict accessibility for many researchers who could otherwise benefit from nanoscale insights. Many existing single-vesicle methods are further restricted to a single application, are validated using only a narrow range of EV sources, offer limited throughput, or depend on data-processing pipelines that are insufficiently described. Furthermore, commercially available platforms for single-vesicle microscopy often do not disclose details of their sample preparation^17^. Collectively, these limitations hinder reproducibility and pose challenges for researchers seeking to implement these techniques in a cost-effective manner.

Here, we present **Mo**lecular **S**ingle-vesicle **A**nalysis and **I**ntegrated **C**haracterization (MOSAIC), a comprehensive framework that enables single-vesicle analysis using a standard total internal reflection fluorescence (TIRF) or confocal microscope. With minimal specialized equipment, low-cost reagents, and straightforward sample preparation, researchers can obtain high-resolution data on EVs, LNPs, liposomes and other natural or synthetic nanovesicles. MOSAIC offers an open-source data-analysis platform with modular structure, intuitive parameter selection and quantitative results. The platform includes three modes of single-particle imaging: (1) colocalization, scans thousands of individual vesicles to identify markers or other molecules, (2) temporal colocalization, monitors vesicles over time to detect molecular interactions or changes in properties or stability, and (3) tracking and diffusion analysis, follows vesicles and their cargo in live cells. We optimized key procedural steps required across all modes of single-vesicle imaging. These include EV immobilization on a passivated glass slide instead of microfabricated assay chips, as well as labeling vesicle membranes, and membrane proteins. The platform can also be used to image any other fluorescent target.

The methodology presented here is not limited to EVs or LNPs but can be adapted to synthetic vesicles and biological isolates to study drug encapsulation, profile surface markers, or investigate interactions with other biomolecules.

## Results

To facilitate quantitative single-vesicle research across disciplines, we developed MOSAIC, a modular imaging platform integrating experimental protocols with open-source data analysis (see MOSAIC software availability and Supplementary Note 3). MOSAIC characterizes three complementary aspects of nanoparticles: molecular composition, temporal interactions, and spatiotemporal dynamics. Here, we present the critical experimental steps, computational workflows, and representative applications of the three complementary imaging modes implemented in MOSAIC (Figure 1).

**Figure 1:**
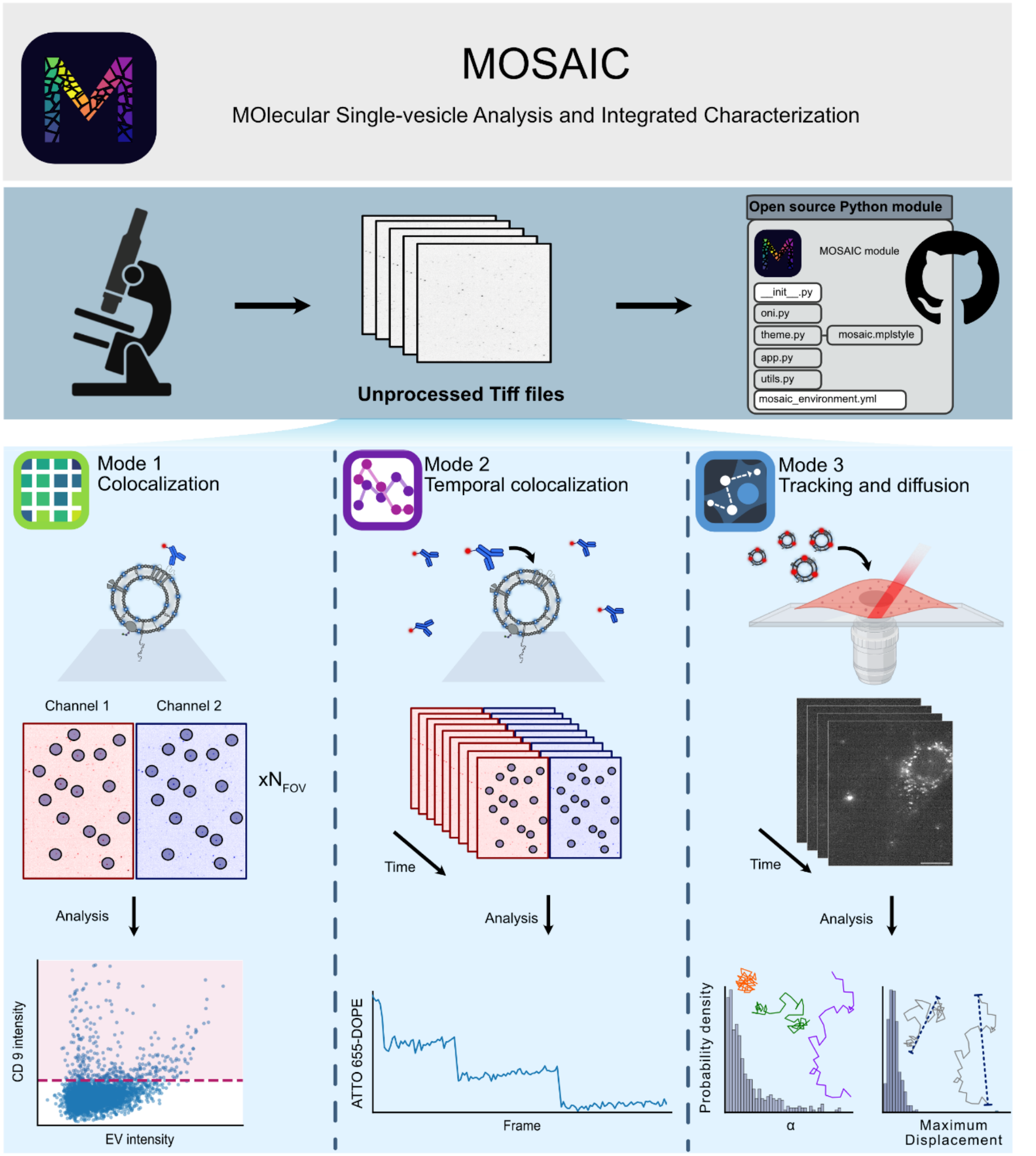
Overview of the MOSAIC platform. An open source Python module for analyzing microscopy data for nanoparticle research. Similar for all three modes is the data import and vesicle spot detection. Mode 1, colocalization, enables high throughput and extracts vesicle intensities of different channels. Mode 2, temporal colocalization, performs drift correction and intensity extraction of vesicles over time. Mode 3, tracking and diffusion, analyzes vesicle motion in live cells by linking particle positions into trajectories.

### Mode 1 - Colocalization

High-throughput detection and molecular characterization of individual nanoparticles across multiple fluorescence channels. Particles are immobilized on a passivated microscopy surface, allowing quantification of relative particle abundance, fluorescence intensity, molecular heterogeneity, and colocalization with fluorescent probes or molecular markers. Applications include the characterization of surface marker distributions on EVs and RNA encapsulation in lipid nanoparticles (LNPs) at the single-particle level. While antibodies can be used to selectively capture vesicle subpopulations, universal capture and membrane labelling enable characterization of broader particle populations.

### Mode 2 - Temporal colocalization

Time-resolved characterization of molecular interactions and functional responses at the single-vesicle level. By monitoring changes in fluorescence intensity across imaging channels over time, this mode enables quantification of molecular recruitment, binding and dissociation kinetics, membrane permeabilization, pore formation, and vesicle fusion^6, 21-26^.

### Mode 3 - Tracking and diffusion

Spatiotemporal characterization of individual vesicle mobility. By linking particle positions across consecutive frames, trajectories are reconstructed to quantify diffusion, confinement, directed motion, and spatial localization. This mode enables investigation of dynamic vesicle interactions with their environment, including intracellular trafficking in living cells^10, 27-30^.

Rather than introducing these imaging modalities as standalone methods, MOSAIC integrates them through shared experimental protocols and a unified computational framework, enabling complementary investigations of nanoparticle composition, molecular interactions, and dynamic behavior at the single-vesicle level.

The three imaging modes described in this manuscript share both experimental and analytical principles. Mode 1, detection and colocalization, and Mode 2, time-resolved dynamics, use TIRF microscopy to selectively illuminate surface-immobilized vesicles with high resolution. The immobilization of EVs or other nanoparticles for Mode 1 and 2 requires passivation of a glass coverslip, and all three modes rely on fluorescent labeling of EVs. Glass surface passivation and EV labeling were therefore evaluated, and the sensitivity of the platform was also compared to nanoparticle flow cytometry as an alternative single-particle analysis method (Figure 2). We compared three commonly used surface chemistries, bovine serum albumin (BSA), poly(L-lysine)-graft-poly(ethylene glycol) (PLL-PEG), and PaCrAm poly(2-methyl-2-oxazoline-random-glycidyl methacrylate) (PAA-PMOXA), which are outlined in Figure 2a. Their purpose is to passivate the surface to sterically prevent contact of vesicles, dyes or other molecules with the glass surface, circumventing non-specific binding, and to provide points of attachment for stable and specific EV or nanoparticle capture.

**Figure 2:**
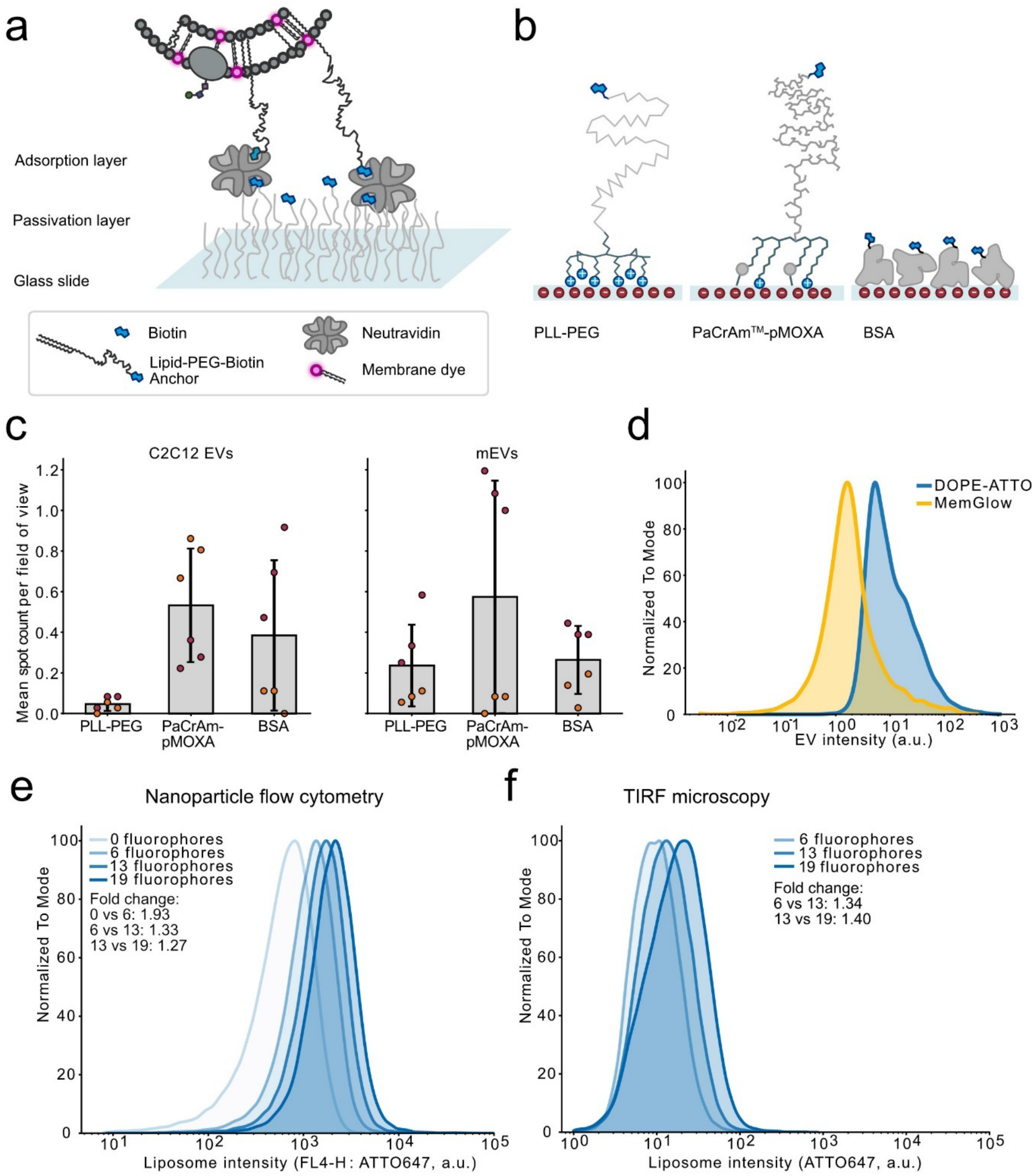
Experimental parameters of single-vesicle imaging. a: Vesicle immobilization principle. The glass slide acts as a substrate for a passivation layer. Biotin groups in the passivation layer provide binding sites for Neutravidin. Neutravidin is the bifunctional linker between the surface and the biotinylated target, here an EV with lipid-anchored PEG-biotin and membrane dye. b: Different passivation techniques of glass surfaces. PLL-PEG forms a self-assembled monolayer on the substrate through electrostatic interactions. PaCrAm-pMOXA uses a different backbone and a combination of covalent silanol bonds and electrostatic interactions. BSA adheres to the surface through electrostatic interactions. c: Quantification of non-specific binding of mEVs and C2C12 EVs to passivated surfaces. The panel shows the mean spot count per field of view. Data points are color-coded by biological replicate and represent the mean count of an individual measurement. Error bars represent the mean standard deviation of all 6 data points. d: Example of the intensity distributions of EVs stained with MemGlow 488 or ATTO 488-DOPE for one representative measurement (n=11470 spots for ATTO 488-DOPE, n=9486 spots for MemGlow). e: Liposomes with increasing numbers of fluorophores measured by nanoparticle flow cytometry. Fold changes are calculated using the median values for each condition. Each condition contained n≥27797 particles. f: Liposomes with increasing numbers of fluorophores measured by TIRF microscopy. Fold changes are calculated from the median intensities for each condition. Each condition had n≥55340 spots. One spot was detected in the condition with 0 fluorophores and excluded from the plot.

BSA adsorbs spontaneously onto the surface and a fraction of biotinylated BSA provides binding sites for avidin proteins. This approach is well-suited for work with DNA origamis^31^, but does not reliably prevent proteins from binding non-specifically. PEG-based passivation was therefore developed to reduce background signal^32, 33^. The positively charged backbone of PLL-PEG adsorbs to the negatively charged glass, and the PEG side chains extend into solution, creating an antifouling brush (see Figure 2b). Poly(acrylamide)-graft-poly(2-methyl-2-oxazoline) (PAcrAm-PMOXA) later emerged as a more stable alternative. Similarly to PLL-PEG, PAcrAm is adsorbed electrostatically, and PMOXA creates the antifouling brush^34^. All three passivation chemistries, BSA, PLL-PEG and PAcrAm-PMOXA, can be conjugated to biotin to introduce attachment points for target structures.

To evaluate non-specific binding of EVs to surfaces treated with these passivation chemistries, we used bovine milk EVs (mEVs) and EVs derived from the mouse myoblast cell line C2C12 (C2C12 EVs), which were isolated and characterized as described previously^6, 35^. Fluorescently labeled EVs without biotinylation were incubated on the respective surfaces and unbound EVs were removed by washing with PBS. The number of fluorescent vesicle spots per field of view was quantified (Figure 2c). PLL-PEG showed the lowest non-specific binding, followed by BSA-biotin. In addition to non-specific EV binding, autofluorescent impurities introduced during surface preparation may contribute to the detected signals. As the surface affinity of nanoparticles and fluorescent labels may vary, non-specific binding should be evaluated for each experimental system. Overall, our results demonstrate that PLL-PEG surfaces are well suited for single-vesicle imaging of EVs.

Mode 3, tracking and diffusion, uses highly inclined and laminated optical sheet (HiLo) microscopy, although confocal imaging is also compatible. Unlike Modes 1 and 2, particles are not immobilized, and surface passivation is not required. Instead, the surface should be selected according to the experimental system. For live-cell tracking in this study, ibidi chamber slides with ibiTreat coating were used.

All three modes rely on fluorescent labeling of the particles of interest. While there are numerous ways to label EVs, many rely on specific marker molecules that are often present only on a subset of vesicles. In contrast, membrane dyes broadly label lipid particles. Different membrane dyes for single-vesicle analysis have been investigated previously^18^. Here, we evaluated two membrane dyes for TIRF microscopy. Both dyes rely on two lipid anchors for stable incorporation into the membrane^36, 37^. MemGlow is a commercially available fluorogenic lipid dye. It shows enhanced fluorescence upon binding to phospholipid membranes and is quenched when forming dye micelles^38^. The second dye was the fluorophore-conjugated phospholipid ATTO 488-DOPE. The lipid DOPE inserts into the EV membrane^39^ and ATTO fluorophores exhibit exceptional brightness. Here, we fluorescently labelled mEVs, immobilized them on PLL-PEG surfaces, and quantified their corrected fluorescence intensities at the single-vesicle level. For both dyes, the intensity distributions exhibited an expected Poisson-like behavior (Figure 2d).

We further compared the sensitivity of the described TIRF platform against another single-vesicle analysis method, nanoparticle flow cytometry^18^. Liposome preparations containing 0 mol %, 0.016 mol %, 0.033 mol %, or 0.05 mol % fluorescent lipids, corresponding to an average 0, 6, 13, or 19 fluorophores per liposome were measured (Supplementary Note 1). The fluorescence intensity was compared across tested conditions (Figure 2e, 2f). Although the distributions of incorporated fluorophores per vesicle overlapped, consistent with the expected log-normal distributions (Figure S1), both detection methods resolved clear shifts in median fluorescence intensity (Figure 2e, 2f). The larger fold-changes observed with TIRF microscopy indicate greater sensitivity under the tested conditions. In contrast to TIRF microscopy, nanoscale flow cytometry detects particles by light scattering and therefore also counts unlabeled and weakly labeled particles.

### Mode 1 - Colocalization

Mode 1 enables high-throughput molecular characterization of individual nanoparticles by quantifying the co-occurrence of fluorescent signals across thousands of particles. As an example, we labelled the membrane of EVs derived from adipose-derived stromal cells (ASC EVs) with ATTO 488-DOPE and the transmembrane protein CD9 with an Alexa-Fluor 647-conjugated antibody (Figure 3a). Data analysis is based on spot detection in a selected channel, here the EV membrane signal, followed by intensity extraction for each spot across both channels.

**Figure 3:**
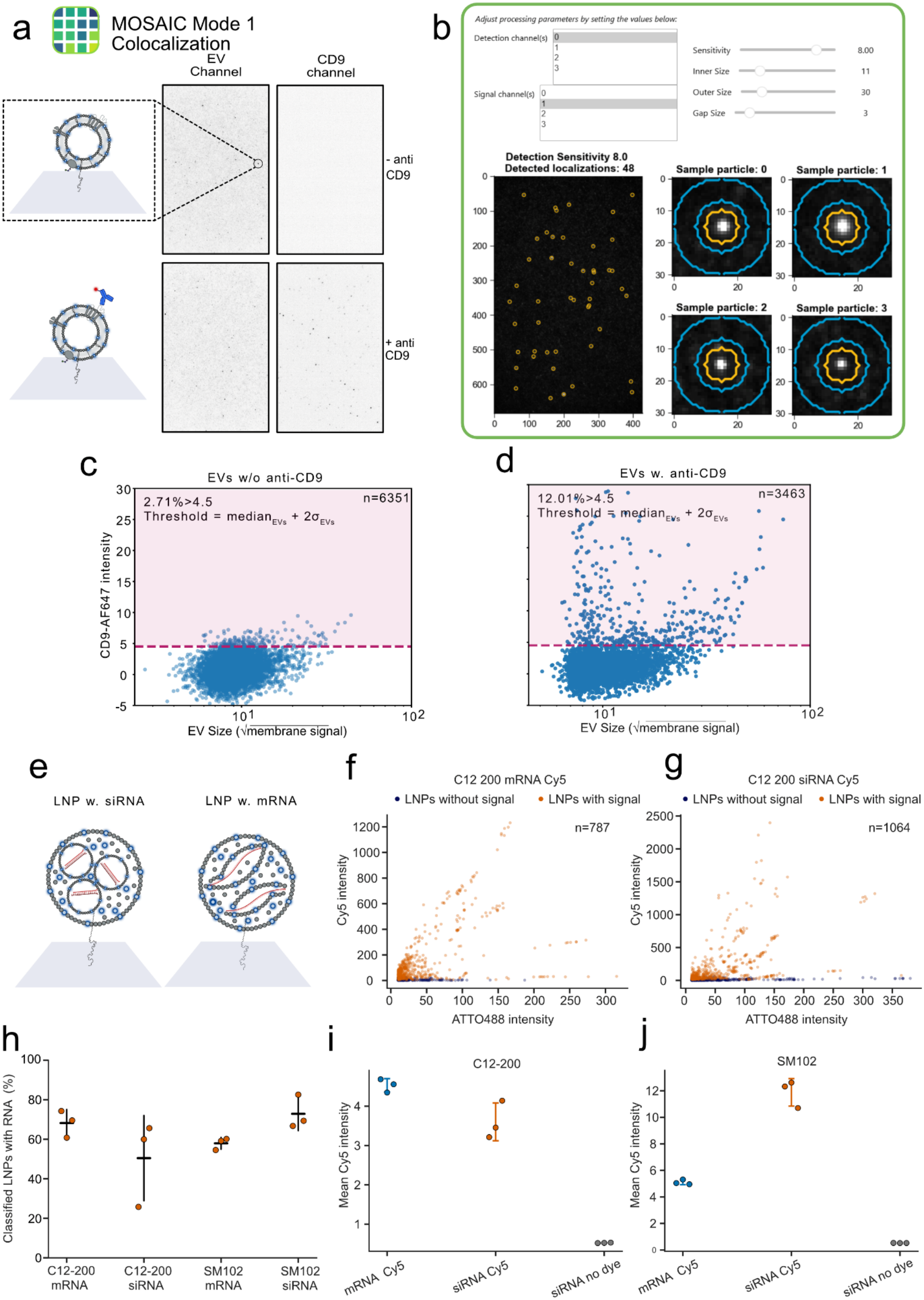
Mode 1 - spatial colocalization using MOSAIC. a: Example of vesicle immobilization and probing. Lipophilic dyes incorporated into EV membranes provide the signal in the membrane channel. Further addition of fluorophore-labelled antibodies results in signals in the antibody channel, here exemplified for the EV-marker CD9. b: MOSAIC provides an intuitive preview for adjusting particle detection parameters. c: Fluorescence intensities from the image analysis approach for colocalization. Without a labeled anti-CD-AF647, 2.71% of detected spots exhibited a positive signal for CD9. d: Vesicles probed for CD9 exhibit 12.01% colocalization with anti-CD9. e: Schematic representation of LNPs with encapsulated fluorescently tagged siRNA or mRNA incorporating ATTO 488-DOPE for single-particle detection and co-localization. f, g: Two-component Gaussian mixture models distinguish and quantify RNA-positive (orange) and RNA-negative (dark blue) subpopulations of C12-200 LNPs formulated with mRNA (f) or siRNA (g). h: Percentage of RNA-positive LNPs identified at the single-particle level. i: Mean detected signal from the cy5 labelled RNA and control sample with non-fluorescent RNA for C12-200 LNPs. All groups differ significantly (p<0.05) by ANOVA with Tukey’s test. j: Mean detected signal from the cy5 labelled RNA and control sample with non-fluorescent RNA for SM102 LNPs. All groups differ significantly (p<0.05) by ANOVA with Tukey’s test.

Spot detection relies on a Laplacian of Gaussian (LoG) algorithm, which identifies blob-like structures by comparing local intensities with their surroundings, providing robustness against variations in illumination and background noise. For spots with a signal-to-background ratio above a defined threshold, fluorescence intensities are integrated across both channels. The spot region of interest (ROI) is defined by a circular mask, and its integrated intensity can be correlated with the number of fluorescent probes present within the diffraction-limited spot. To account for local background variations, the integrated spot intensity is corrected using the median pixel intensity of the surrounding background region (Figure 3b). A gap between the ROI and background mask prevents contamination of the background estimate by diffraction-spread fluorescence. For each spot, its position, width (sigma, σ), index, frame, and fluorescence intensities are recorded for downstream analysis.

Mode 1 of MOSAIC visualizes corrected spot intensities as histograms for individual channels and as scatterplots correlating intensities across channels. For CD9-labelled EVs, 12% of the particles detected in the membrane channel exhibited fluorescence intensities above the threshold in the antibody detection channel (Figure 3d). The threshold was defined as the mean plus two standard deviations of the intensity measured for EVs without antibody labelling. Assuming a Gaussian background distribution, 2.3% of particles in the negative control would be expected to exceed this threshold, consistent with the experimentally observed fraction of 2.7% (Figure 3c). Importantly, variations in antibody labelling efficiency and epitope accessibility may limit detection, potentially leading to an underestimation of the true CD9-positive EV fraction.

To demonstrate the applicability of Mode 1 beyond natural vesicles, we additionally investigated RNA encapsulation in lipid nanoparticles (LNPs) at the single-particle level (Figure 3e, Supplementary Note 3). LNPs were formulated using either SM-102 or C12-200 as the ionizable lipid, incorporating ATTO 488-DOPE for particle detection and encapsulating Cy5-labelled mRNA or siRNA, with unlabeled siRNA serving as a negative control. This enabled detection of individual LNPs in the membrane channel and quantification of their associated RNA fluorescence in the Cy5 channel. LNPs formulated with fluorescently labelled RNA exhibited a significant shift in Cy5 fluorescence intensity relative to the negative control, consistent with RNA incorporation (Supplementary Figure 3).

LNPs are known to exhibit considerable heterogeneity in both particle size and RNA loading. Interestingly, across both lipid formulations and RNA types, we identified two distinct populations based on RNA fluorescence intensity, consistent with recent single-particle studies of LNP heterogeneity ^40^. Using a two-component Gaussian mixture model, we distinguished and quantified RNA-positive and RNA-negative particle populations (Supplementary Figure 4), revealing distinct subpopulations within each formulation (Figures 3f, 3g, Supplementary Figure 5).

RNA loading was highly heterogeneous, with particles exhibiting higher membrane fluorescence, indicating larger particles, generally accommodating more RNA. While minor differences were observed in the fraction of RNA-positive LNPs across formulations (Figure 3h, Supplementary Figure 6), the amount of RNA associated with individual particles differed significantly between lipid formulations and RNA types (Figures 3i, 3j).

Together, these examples demonstrate the ability of Mode 1 to resolve molecular heterogeneity across both biological and synthetic nanoparticles. By analyzing thousands of individual particles, MOSAIC enables the detection of rare molecular signatures, identification of distinct particle subpopulations, and quantification of correlations between particle properties, such as relative size, molecular abundance, and cargo loading. Beyond vesicle composition, this approach enables investigations of protein-membrane interactions, epitope accessibility, biomolecular corona, and molecular binding preferences across heterogeneous vesicle populations. Combined with multicolor labelling and competition assays, Mode 1 can further reveal whether molecules preferentially associate with the same vesicles, compete for membrane binding, or exhibit distinct membrane preferences. By moving beyond population-averaged measurements, MOSAIC Mode 1 provides a quantitative framework for linking nanoparticle properties to molecular composition and membrane interactions at the single-particle level.

### Mode 2 - Temporal colocalization

Mode 2 of MOSAIC resolves temporal molecular interactions and functional responses at the single-vesicle level by monitoring changes in fluorescence intensity over time. It enables the characterization of complex interactions of membranes, proteins, and other molecules. We demonstrate this mode by counting fluorophores per liposome using stepwise photobleaching. While this example relies on single-channel imaging, multicolor imaging enables the characterization of temporal colocalization and dynamic molecular interactions.

Mode 2 relies on the same glass-surface passivation and immobilization strategies as Mode 1, but instead of scanning several FOVs, it repeatedly images one FOV at chosen time intervals (Figure 4a).

**Figure 4:**
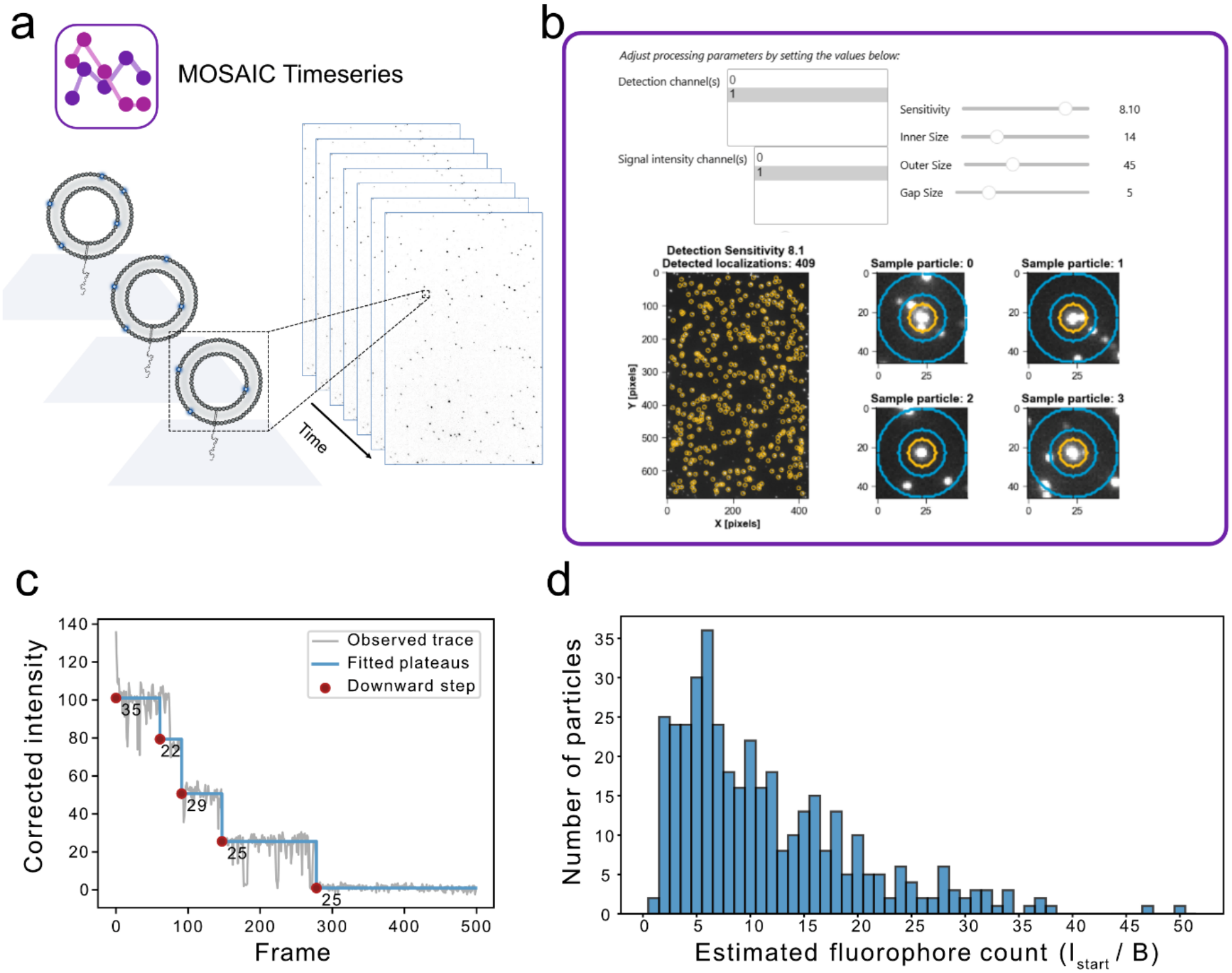
Mode 2 - Temporal observation of bleaching steps in liposomes. a: Schematic experiment setup. Immobilized liposomes are imaged over time. b: Chosen parameters and preview for the particle identification. c: Intensity trajectory of one representative particle with hidden Markov model (HMM) analysis of stepwise bleaching. 10 liposomes were analyzed with HMM d: Estimation of fluorophore count per liposome. The initial intensity I_start_ of each liposome was divided by the average intensity determined per bleaching step by HMM.

Similar to Mode 1, spot identification and intensity extraction are performed using the same detection algorithm. However, as time-lapse imaging is inherently susceptible to sample drift, the module employs coarse-grained drift correction preprocessing. Here, the Trackpy implementation of particle localization and Crocker-Grier linking is performed as the initial step ^41, 42^. The resulting trajectories are used to calculate the mean displacement of particles across the field of view (FOV), which serves as the estimate of global drift between frames. Drift correction is then applied by offsetting the recorded image stack while preserving image boundaries using a buffer region. Following this pre-processing, spots are identified from a maximum projection of a specified set of frames of the time-lapse to include weaker signals from possible particles that might be otherwise obscured by imaging noise using only a single frame for localization. Similar to the spot identification in Mode 1, this projection is then subject to a Gaussian kernel filter before spot identification is performed using the LoG and intensities of the spots are determined using the circular masks for integration and background correction (Supplementary Note 3 and 4).

The resulting fluorescence intensity trajectories reveal the temporal behavior of individual particles (Figure 4c). Stepwise photobleaching enables molecular counting by resolving individual fluorophore bleaching events, either manually or using automated algorithms such as hidden Markov models (HMMs) ^43, 44^. MOSAIC implements HMM-based analysis, as illustrated for a representative liposome (Figure 4c, Supplementary Note 4).

A subset of reference particles is used to determine the intensity per fluorophore. The initial fluorescence value of each spot is then divided by the per-fluorophore intensity, to estimate the number of fluorophores for each measured particle. This estimation can also be applied to individual vesicles for which the individual steps are less clear, for example because of fluorophore blinking. The analyzed liposomes showed the expected Poisson distribution, with a peak at 6 fluorophores per liposome (Figure 4d).

Beyond molecular counting, Mode 2 enables real-time characterization of molecular interactions and functional membrane responses. By combining multicolor imaging with quantitative fluorescence intensity analysis, MOSAIC can resolve molecular recruitment, binding and dissociation kinetics, transmembrane protein transport, vesicle fusion, and membrane permeabilization. Simultaneous imaging of membrane-associated and encapsulated fluorophores further enables direct correlation of molecular interactions with functional membrane responses [^21, 22, 25, 26^].

### Mode 3 - Tracking and diffusion

Mode 3 of MOSAIC tracks fluorescent nanoparticles over time to characterize their individual spatiotemporal motion. The module supports datasets recorded by HiLo microscopy. For the example presented here, HiLo illumination was used to reduce background fluorescence and achieve a high signal-to-noise ratio (SNR) enabling detection of single particles in live cells over time. The software identifies each particle, integrates its fluorescence signal, and links its positions across consecutive frames to reconstruct its trajectory (Figure 5a). We present the module using an example of a previously described nucleic acid scaffold forming a four-arm junction^45^. This approximately 4 nm wide structure is fluorescently labeled, stable in serum, and can be spontaneously taken up by cells.

**Figure 5:**
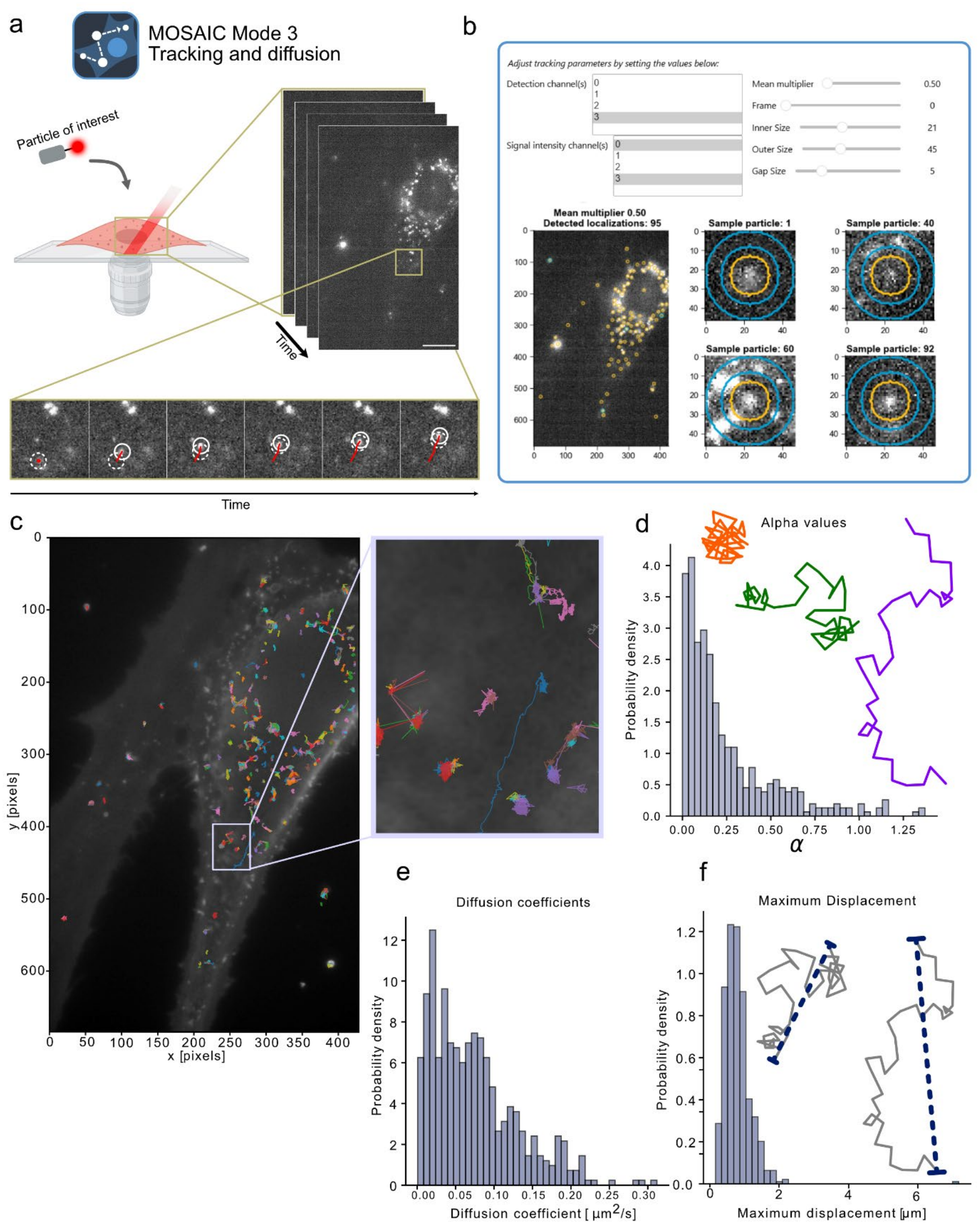
Mode 3 - Spatiotemporal behavior of nanoparticles in cells. Schematic of a fluorescently labeled particle of interest (here: 4-armed nucleic acid scaffold), the microscope setup and example data of particle movement. b: Parameter input options and preview for the particle identification. c: Detected tracks colored by particle ID. Zoom-in shows more detailed trajectories of particle exemplifying superdiffusion (blue), normal diffusion (green) and subdiffusion (e.g. red). d: Histogram of alpha values of all tracks and schematic of representative tracks with low, medium and high alpha value, representing subdiffusive, normal diffusive and superdiffusive behavior. e: Diffusion coefficients of all tracks. f: Maximum displacement of all tracks and schematic of tracks with high and low values.

Using the same interface as in Modes 1 and 2, Mode 3 detects particles in each frame and allows users to inspect the detected particles and their corresponding background corrections (Figure 5b, Supplementary Note 5). In addition, Mode 3 accepts user-defined tracking parameters, for detection and linking using Trackpy^46^ and for biophysical interpretation of the particle behavior. The parameters include i) the memory, which specifies how many consecutive frames a particle may be undetected while still being linked to its original trajectory, ii) the search range, which defines the maximum linking distance in pixels between detections in consecutive frames, iii) the temporal resolution of the recorded dataset, which specifies the time between frames, and iv) the pixel size of the recorded dataset, which converts particle coordinates from pixels to micrometers. Together, these parameters enable particles to be tracked across frames and their movement to be quantified in physical units. After selecting the parameters and running the software, all particle trajectories can be inspected in an automatically generated overlay with the cell image (Figure 5c) colored for each identification (ID) for individual particles and color-coded for the length of the trajectories (Supplementary Figure 9).

For each trajectory, MOSAIC calculates several parameters to characterize and quantify particle motion (Figure 5d, 5e, 5f). The mean squared displacement (MSD) is calculated as a function of time (t) and fitted to a power-law relationship, MSD(t) = b·t^α^, where b is the generalized transport coefficient and α is the anomalous diffusion exponent, which describes the type of particle motion. Values of α around 1 are consistent with Brownian-like diffusion (normal diffusion), whereas values below or above 1 indicate subdiffusive or superdiffusive behavior, respectively^47^. Subdiffusion occurs when a particle is confined, bound, or otherwise limited in its diffusion, superdiffusion indicates directed motion, such as active transport of a particle. In the example data, the low α indicates subdiffusive behaviour of the tracked nucleic acid scaffold (Figure 5d). In addition, the single-particle diffusion coefficient (D) is calculated in two dimensions given as 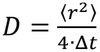, from dividing the Root-mean-square displacement distance ⟨*r*^2^⟩ with 2 times the number of dimensions and the corresponding time intervals (Figure 5e). The software also calculates the maximum displacement, defined as the greatest straight-line distance from the particle’s starting point (Figure 5f). Further quantification parameters include the trajectory efficiency and fractal dimension, providing complementary information about the spatial extent, directionality, and geometrical complexity of particle motion (Supplementary Figures 7 and 8).

To characterize spatial confinement, a trappedness parameter is calculated using the relationship described by Saxton, based on the diffusion coefficient, the observation time, and the maximum distance between positions along the trajectory (Supplementary Figure 7c). Importantly, MOSAIC implements the base-10 formulation of the original Saxton equation, retaining both the logarithmic base and the derived coefficients ^48^. The confinement probability is calculated as 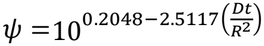, and trappedness is defined as *p*_*t*_ = 1 − *ψ*. Substituting the power of ten with a natural exponential, as done in some tracking algorithms, without rescaling the coefficients alters the calculated values. By retaining the original formulation, MOSAIC ensures mathematical consistency with Saxton’s derivation. For further description of derivative trajectory descriptors, see Supplementary Note 7.

Mosaic Mode 3 also extracts the fluorescence intensities of the particles and the intensities from the co-localized spot in another channel, allowing users to investigate whether the particles co-localize with intracellular compartments or other fluorescently labeled objects of interest.

The resulting trajectories and quantitative descriptors can be used to compare particle mobility and spatial confinement between experimental conditions. Combined with fluorescence information, these measurements provide a framework for investigating the intracellular behavior and interaction partners of fluorescently labeled nanoparticles and their potential biological fate as we and others have shown before^10, 27, 30, 49^.

## Conclusions

Here, we introduce MOSAIC as a platform for multidimensional single-vesicle and single-particle characterization, integrating experimental protocols and open-source computational analysis within a unified framework. Through three complementary imaging modes, MOSAIC enables quantitative characterization of molecular composition, temporal molecular interactions, and spatiotemporal dynamics. The described workflows are relevant to research ranging from biological nanoparticles such as EVs or viruses to synthetic nanoparticles like liposomes, LNPs, or nucleic acid scaffolds

We demonstrated the applicability of MOSAIC for measuring liposomes, LNPs, EVs from cell culture and bovine milk, and nucleic acid scaffolds. High-throughput colocalization analysis revealed molecular heterogeneity within EV and LNP populations, identifying distinct RNA-positive and RNA-negative LNP subpopulations and differences in RNA loading across lipid formulations and RNA types. Time-resolved imaging enabled quantitative molecular counting through stepwise photobleaching, while live-cell single-particle tracking enabled characterization of intracellular nanoparticle dynamics through complementary biophysical trajectory descriptors.

The provided protocols for sample processing are advantageous over previously described methods in several aspects. Glass coverslips are cleaned by sonication in Hellmanex, Milli-Q water, and ethanol, followed by plasma activation prior to passivation. This procedure avoids the use of hazardous chemicals such as piranha solution, commonly used for glass cleaning and surface activation^50, 51^. We compare three surface passivation approaches: PLL-PEG, PAcrAm-PMOXA, and BSA, and find all suitable for single-vesicle studies, with low levels of non-specific binding. Among tested approaches, PLL-PEG surfaces exhibited lowest levels of non-specific binding for both mEVs and C2C12 EVs. Additionally, surface passivation methods described here enable the capture of lipid vesicles such as EVs, independent of their protein markers, thereby minimizing the potential bias towards specific EV subpopulations inherent to antibody-based capture approaches. Additionally, both MemGlow and ATTO-DOPE enabled fluorescence detection of individual EVs. Furthermore, comparison with nanoparticle flow cytometry revealed larger fluorescence intensity fold changes using TIRF microscopy under the investigated conditions.

Sensitive fluorescence imaging of single vesicles requires attention to several factors. Many fluorophores are lipophilic and can adhere to vesicles non-specifically. Fluorophores must therefore be carefully selected, and appropriate controls should be included. Furthermore, fluorophores as well as other dyes can adhere to the imaging surface non-specifically. We therefore recommend a control in which the dye is added to the surface without its target, to quantify background signal.

The MOSAIC software offers further benefits. Its modular structure enables optimization of steps, e.g. EV labeling, relevant to several readout methods. Research questions including the presence of molecules, interactions of EVs or molecules, and studies in cells can therefore be answered using a single platform. This includes data analysis, where EV detection is comparable across modes. MOSAIC also allows the import of various data formats. The OME-TIFF format and Bioformats ^52^ packages allow for cross-platform data handling and are not limited to a single manufacturer or system. Thus, any TIRF microscope can be used for image acquisition. As shown previously, confocal microscopes can also be used for single-vesicle imaging^15^. Although the sensitivity is lower, it is sufficient for studies with well-labeled or abundant targets. The MOSAIC analysis platform is available free and open source through GitHub (https://github.com/Malle-Lab/MOSAIC). MOSAIC includes not only spot detection, but also downstream analysis. In parallel, all data are exported to allow for additional customized analysis.

Previous research underscores the relevance of single-vesicle and single-particle imaging across a wide range of applications. Setups similar to Mode 1 have for example been used to study diagnostic markers and subpopulations of EVs^53, 54^ and EV-associated RNA^55^. Temporal colocalization similar to Mode 2 was used to study the interactions of membranes with α-synuclein^5^ or nanopores^22^, fusion events of liposomes^6, 26^, or cargo release of LNPs^56^. Tracking of single particles similar to Mode 3 enabled the observation of payload delivery of nanoscaffolds to cells^10^, motion of cellular receptors and endocytic structures^57^, or interaction of viruses with cells^58^. By integrating these complementary approaches into a single experimental and computational framework, MOSAIC facilitates their broader adoption and application across diverse nanoparticle systems and research questions.

Besides studies using approaches similar to MOSAIC, several related alternatives are available. In the recent years, super-resolution methods like stochastic optical reconstruction microscopy (STORM) have successfully been applied to EVs and other nanoparticles^59^. In contrast to single-molecule localization microscopy (SMLM) techniques, MOSAIC is diffraction-limited and cannot resolve the nanoscale spatial organization of individual molecules within vesicles. Instead, MOSAIC provides complementary information through high-throughput molecular characterization, time-resolved fluorescence measurements, and spatiotemporal tracking.

Additionally, MOSAIC is versatile regarding imaging temperature and buffer conditions. This flexibility is particularly relevant when investigating molecular interactions and particle dynamics under different experimental or physiologically relevant conditions. The surface passivation and vesicle immobilization strategies described above are moreover transferable and thus equally relevant to imaging vesicles by STORM or other single-molecule localization SMLM techniques.

Single-particle tracking has recently been advanced by a deep-learning-assisted algorithm, that subdivides tracks based on their diffusion^27^. While this approach is superior in predicting biological function, it is also more complex and requires training data. It is therefore suitable for downstream analysis of datasets, while MOSAIC offers simple, fast analysis.

Besides fluorescence microscopy, methods like nanoparticle flow cytometry or single-particle interferometric reflectance imaging sensor (SP-IRIS) obtain similar information about individual nanoparticles^17, 18^. While these techniques typically rely on dedicated instrumentation, MOSAIC provides an accessible and complementary approach based on conventional fluorescence microscopy equipment.

By integrating molecular composition, temporal interactions, and spatiotemporal dynamics within a unified platform, MOSAIC provides a quantitative framework for investigating the inherent heterogeneity of biological and synthetic nanoparticles. Its broad applicability extends from fundamental investigations of biomolecular interactions and membrane biophysics to the characterization and rational design of nanoparticle-based diagnostic and therapeutic drug delivery vehicles.

## Methods

### EV isolation

EVs of three different origins were used: the mouse myoblast cell line C2C12, bovine milk, and immortalized human adipose-derived stromal cells.

C2C12 cells (ATCC CRL-1772) were cultured in media (DMEM supplemented with 10% FBS and 1 % penicillin-streptomycin). Forty-eight hours before C2C12 EV collection, the cells were washed twice with PBS, and the media was replaced with EV-depleted media (DMEM supplemented with 10% EV-depleted FBS and 1 % penicillin-streptomycin). EVs were isolated from cell conditioned media as described before^6^. Briefly, EVs were isolated through serial centrifugation. After removal of cells and cell debris, the supernatant was filtered through a 0.2 μm vacuum filtration unit (VWR), followed by ultracentrifugation at 119 000 g for 2 hours at 4 °C. The EV containing pellet was resuspended in PBS, and up-concentrated using Amicon centrifugal filtration (MWCO 100 kDa). EVs were added after pre-wetting the column and centrifuged at 3 500 g. The EVs were purified using qEV columns (IZON) following the manufactures instructions. The default purified collection fractions were analyzed by NTA and Qubit, and EV-containing fractions were pooled.

Milk EVs (mEVs) were isolated as described previously ^35^. In brief, raw bovine milk was defatted by centrifugation, and casein was removed to obtain a casein-reduced milk fraction. EVs were then separated from residual casein and soluble whey proteins by size-exclusion chromatography, and EV-containing fractions were pooled. The isolates were previously characterized by nanoparticle tracking analysis, electron microscopy, and immunoblotting ^35^.

Adipose-derived stromal cells (ASC/TERT300) (ASC EVs) were provided by Evercyte GmbH. Cells were cultured using the Mesencult ACF Plus Culture Kit (STEMCELL TECHNOLOGIES) supplemented with GlutaMAX-I and G418 until they reached 70 % confluency. Medium was replaced with Opti-MEM. After 48 hours, the supernatant was collected and EVs were isolated by tangential flow filtration (TFF) as described before ^55^.

### Liposome preparation

Small unilamellar liposomes were prepared by thin-film hydration followed by freeze–thaw cycling and membrane extrusion. Lipid mixtures contained 1 mol% 1,2-dioleoyl-sn-glycero-3-phospho-(1′-rac-glycerol) (DOPG), 0.016, 0.033, or 0.05 mol% ATTO 655-conjugated 1,2-dioleoyl-sn-glycero-3-phosphoethanolamine (ATTO 655-DOPE) (ATTO-TEC), and 98.484, 98.467, or 98.45 mol% 1,2-dioleoyl-sn-glycero-3-phosphocholine (DOPC), and 0.5% 1,2-distearoyl-sn-glycero-3-phosphoethanolamine-N-[biotinyl-(polyethylene glycol)-2000] (DSPE-PEG(2000) Biotin), respectively (all lipids purchased from Avanti Research, USA). Lipids dissolved in chloroform were combined at the desired molar ratios in glass vials. The organic solvent was removed under a stream of nitrogen, and the resulting lipid film was further dried under vacuum for 1 h to remove residual solvent.

Dried lipid films were hydrated in filtered Dulbecco’s phosphate-buffered saline (DPBS), thoroughly vortexed, and allowed to equilibrate for 30 min at room temperature. The lipid suspensions were subsequently subjected to ten freeze-thaw cycles and extruded through 50 nm polycarbonate membranes using an Avanti Mini-Extruder to generate a population of small unilamellar vesicles.

The expected number of fluorescent lipids incorporated per vesicle was estimated from the lipid composition and vesicle geometry – see Supplementary note 1.

### Lipid Nanoparticle preparation

Two lipid nanoparticle (LNP) formulations were prepared using a nanoprecipitation method. For the SM102-LNP formulation, 50 mol% SM102, 38.5 mol% cholesterol, 10 mol% 1,2-distearoyl-sn-glycero-3-phosphocholine (DSPC), and 1.5 mol% 1,2-dimyristoyl-rac-glycero-3-methoxypolyethylene glycol-2000 (DMG-PEG-2000) were combined in absolute ethanol. Nanoparticle self-assembly was induced by rapidly introducing acetate buffer (200 mM, pH 5.5) into the lipid solution under continuous stirring, resulting in the formation of empty LNPs (SM102-LNPs). To enable fluorescence visualization and surface immobilization for single-particle imaging, ATTO 488-DOPE and DSPE-PEG(2000) Biotin were incorporated into the lipid mixture prior to nanoparticle formation, each at 0.5 mol% relative to the total lipid content. For the C12-200 formulation (C12-200-LNPs), SM102 was replaced with an equivalent mass of C12-200, while the amounts of the remaining lipid components were kept constant, resulting in a molar ratio of 38.4:47.4:12.3:1.8 (C12-200: cholesterol:DSPC:DMG-PEG-2000).

For RNA loading, either naked or Cy5-labeled siRNA or mRNA was mixed with the preformed LNPs at nitrogen-to-phosphate (N/P) ratios of 3 and 6, respectively, followed by incubation for 15 min at room temperature. EGFP-targeting siRNA (siEGFP; sense: 5 ′ - GACGUAAACGGCCACAAGUTC-3 ′ ; antisense: 5 ′ -ACUUGUGGCCGUUUACGUCGC-3 ′ ) was purchased from Ribotask (Denmark). For fluorescence imaging, siEGFP was labeled at the 3′- terminal amino group of the sense strand using a Cy5 NHS ester. Cy5-labeled EGFP mRNA was purchased from TriLink BioTechnologies (catalog no. L-7701).

### Functionalization of glass coverslips

Glass coverslips were cleaned by sonicating them three times submerged in a detergent (2 % (v/v) Hellmanex (Hellma, Germany)), three times in Milli-Q ultrapure water (MilliporeSigma), one time in ultrapure water, and lastly in 96 % (v/v) ethanol. They were activated by plasma treatment for 5 min and coated with the respective passivation layer. PLL-PEG and biotinylated PLL-PEG were mixed in a 1:100 ratio (SuSoS AG). PaCrAm-PMOXA (SuSoS AG) was biotinylated in a DBCO-azide reaction to obtain 0.005 % biotinylated molecules. PLL-PEG and PaCrAm-PMOXA were applied to the surface at a concentration of 0.25 g/L. Alternatively, BSA-Biotin (Thermo Scientific) (0.4 g/L) was added to the glass surface. After 30 min incubation, excess solution was washed off using ultrapure water and a microscopy chamber (sticky-Slide VI 0.4, ibidi) was attached to the surface. Neutravidin (Thermo Scientific) stored at 1 g/L in 10 mM HEPES buffer was diluted in Milli-Q and used at a concentration of 0.1 g/L, to cover the biotin sites and offer attachment points for the biotin-labeled samples.

### Microscope setup and shared imaging conditions

Single-particle measurements were conducted on an Oxford Nanoimager S system (Oxford NanoImaging, Oxford, UK), an inverted total internal reflection fluorescence (TIRF) microscope. Imaging was performed using a 100× oil-immersion objective with a numerical aperture of 1.41. Experiments were conducted at room temperature, with the imaging chamber maintained at 28.2 °C. Images had a frame size of 428 × 684 pixels and a 16-bit grayscale dynamic range. With a pixel size of 117 nm, this corresponded to a physical FOV of approximately 50 × 80 µm.

### Membrane labeling and non-specific binding of EVs

For experiments on membrane dye comparison and non-specific binding to passivated surfaces, mEVs and C2C12 EVs were used.

EVs were each labeled with either 3.87 µM ATTO 655-DOPE (600 molecules per EV) or with 0.1 μM MemGlow (Cytoskeleton, USA) for 30 min at room temperature. Labeling with ATTO 655-DOPE was performed by incubation at 37°C for 1 h at 300 rpm, followed by washing with Amicon filtration columns (MWKO 100 kDa) following the manufactures instructions as described above under EV isolation. MemGlow was not washed away, as excessive dye forms quenched micelles.

All EVs were also labeled with 300 molecules of Biotin-DSPE per EV for 30 min at 37°C. PLL-PEG slides were prepared as described above. EVs were incubated for 2 min before washing unbound EVs away with PBS. 3 x 36 images were acquired per condition. Images were acquired using the 640 nm laser with 20% laser power, with an exposure time of 200 ms and TIRF illumination angle.

Non-specific binding experiments were carried out using mEVs and C2C12 EVs. EVs were labeled with 600 molecules ATTO 655-DOPE per EV as described above. The PLL-PEG, PAA-PEG, and BSA slides were prepared as described above. EVs and liposomes were diluted to concentrations of 2.92^*^10^9^ EV/mL and approximately 5^*^10^9^ liposomes/mL. For each surface type EVs and liposomes were incubated for 5 min before washing with PBS. 3 x 36 images were acquired per condition, using two surfaces of each type. Images were acquired using the 640 nm laser with 20% laser power, with an exposure time of 200 ms and TIRF illumination angle.

Prior to imaging of LNPs, PLL PEG slides were prepared as described above. Before adding the LNPs, the PBS in each well was replaced with nuclease-free water. For all samples, LNPs were incubated for 5 min for immobilization. After immobilization, residual ethanol removal, buffer exchange, and removal of unbound LNPs were performed by pump rinsing (Baoding Shenchen Precision Pump Co., Ltd., Baodin, China) of the surface with nuclease-free water. 3 x 36 images were acquired per condition and repeated on a fresh surface. Images were acquired using alternating lasers with 8% laser power for the 488 nm laser and 2% laser power for the 640 nm laser, with an exposure time of 200 ms and TIRF illumination angle.

### Nanoparticle flow cytometry

Liposomes were measured with a CytoFLEX Nano (Beckman Coulter) small particle flow cytometer. Liposomes were diluted to yield 500 to 1500 events per second. Background signal and double-events were removed by gating as shown in Supplementary Figure 1. Each sample was recorded for 1 min at a flow rate of 1 µL/min.

The trigger threshold for event detection was based on VSSC1-H and set to 410. The detector was set to 89. The parameter gains were the following: FL4-H: 3000, SSC1-H: 234, SSC2-H: 55.

### Antibody labeling of EVs and detection of colocalization

For CD9 detection, 5^*^10^9^ ASC-derived EVs were used per condition. A mouse anti-human CD9 antibody with Alexa Fluor 647 (clone HI9A, BD Pharmingen) was pre-incubated in a solution of 3 % BSA for 30 min and spun for 5 min at 16 000 g to remove aggregates. The supernatant was added to EVs at a final dilution of 1:33 in PBS for 16 h at 4°C. Next, EVs were labeled with 300 molecules ATTO 488-DOPE and 200 molecules Biotin-DSPE per EV for 15 min at 37°C. PLL-PEG slides were prepared as described above. EVs were incubated on the surface for 5 min and unbound EVs were washed away using PBS. 48 images were acquired per condition with alternating laser power of 3 % for the 488 nm laser and 14 % for 640 nm laser. The exposure time was 200 ms and TIRF illumination angle.

### Time series of liposomes

Liposomes were formulated with biotinylated lipids and varying amounts of fluorescently labelled lipids. Following introduction into imaging chambers functionalized with PLL-PEG, the vesicles were allowed to interact with the surface until immobilization was achieved, yielding approximately 400 liposomes per FOV. Following immobilization, unbound vesicles were removed by rinsing the chamber with three chamber volumes of imaging buffer.

Fluorescence excitation was provided by a 640 nm solid-state laser, operated at 25 % of the available laser power. Images were acquired with an exposure time of 200 ms using TIRF illumination angle.

The data were analyzed using MOSAIC. Briefly, for a subset of particles, a three-component Gaussian mixture model (GMM) was fitted to the intensity distribution. Photobleaching steps were identified by segmenting intensity traces into approximately constant plateaus using dynamic programming, followed by detection of significant downward intensity transitions. The common single-fluorophore brightness was estimated from the pooled step heights, and each step was assigned an integer multiplicity based on its intensity relative to this value. Fluorophore counts per particle were calculated by summing the estimated multiplicities of detected bleaching steps.

### Acquisition of real-time imaging data

bEnd.3 cells (ATCC, CRL-2299) were cultured and imaged as described previously^10, 30^. Fluorescently labelled Holliday junctions (HJs), based on the four-arm nucleic acid scaffold described previously^45^, were used for imaging. Each HJ was functionalized with four SeTau fluorophores (SETA BioMedicals) for fluorescence detection. Live-cell time-lapse imaging was performed using an Oxford Nanoimager microscope equipped with a 100× oil-immersion objective (NA 1.4) at 37 °C and using HiLo illumination. Images were acquired with alternating laser excitation at 488 and 640 nm, with an exposure time of 50 ms and a temporal resolution of 100 ms. Dual-channel images were acquired in 16-bit grayscale at 428 × 684 pixels per channel, corresponding to a field of view of approximately 50 × 80 μm.

## Data and code availability

The authors declare that the underlying data and source data of this study are available under https://anon.erda.au.dk/cgi-sid/ls.py?share_id=CrTpZDauB7. All developed code is available at https://github.com/Malle-Lab/MOSAIC.

### MOSAIC software availability

The MOSAIC software is available at https://github.com/Malle-Lab/MOSAIC.

## Acknowledgements

We would like to acknowledge Jan Trige Rasmussen and Christian Bredgaard Juul for providing us bovine milk EVs. We further acknowledge our sources of funding, which are Novo Nordisk Foundation grant NNF23OC0081177 (RNA-META) for H.W., Lundbeck Foundation grant No. RR380-2021-1393 and European Research Council (ERC stg) 101303155 - SPARTA for M.G.M and Danish National Research Foundation grant no. 135 (CellPAT) for B.H.B., E.A.S. and financing the ONI microscope. We would like to thank the FACSCore Facility, Aarhus University for the use of equipment and the Carlsberg Foundation, grant CD23-1020 for providing the Cytoflex Nano (Beckman Coulter).

## References

(1) Polack, F. P.; Thomas, S. J.; Kitchin, N.; Absalon, J.; Gurtman, A.; Lockhart, S.; Perez, J. L.; Marc, G. P.; Moreira, E. D.; Zerbini, C.; et al. Safety and Efficacy of the BNT162b2 mRNA Covid-19 Vaccine. New England Journal of Medicine 2020, 383 (27), 2603–2615. DOI: doi:10.1056/NEJMoa2034577.

(2) Fix, M.; Melia, T. J.; Jaiswal, J. K.; Rappoport, J. Z.; You, D.; Söllner, T. H.; Rothman, J. E.; Simon, S. M. Imaging single membrane fusion events mediated by SNARE proteins. Proceedings of the National Academy of Sciences 2004, 101 (19), 7311–7316. DOI: doi:10.1073/pnas.0401779101.

(3) Veit, S.; Paweletz, L. C.; Bohr, S. S.-R.; Menon, A. K.; Hatzakis, N. S.; Pomorski, T. G. n. Single Vesicle Fluorescence-Bleaching Assay for Multi-Parameter Analysis of Proteoliposomes by Total Internal Reflection Fluorescence Microscopy. ACS Applied Materials & Interfaces 2022, 14 (26), 29659–29667. DOI: 10.1021/acsami.2c07454 (accessed 9/3/2026).

(4) Holmstrøm, T.; Galsgaard Malle, M.; Wu, S.; Jensen, K. J.; Hatzakis, N. S.; Pedersen, C. M. Carbohydrate-Derived Metal-Chelator-Triggered Lipids for Liposomal Drug Delivery. Chemistry – A European Journal 2021, 27 (23), 6917–6922. DOI: 10.1002/chem.202005332.

(5) Bro/chner, B. V.; Zhang, X.; Nielsen, J.; Kjems, J.; Otzen, D. E.; Malle, M. G. Single-vesicle Tracking of α-Synuclein Oligomers Reveals Pore Formation by a Three-Stage Model. ACS Nano 2025, 19 (36), 32108–32122. DOI: 10.1021/acsnano.5c04005 From NLM.

(6) Malle, M. G.; Song, P.; Löffler, P. M. G.; Kalisi, N.; Yan, Y.; Valero, J.; Vogel, S.; Kjems, J. Programmable RNA Loading of Extracellular Vesicles with Toehold-Release Purification. J Am Chem Soc 2024, 146 (18), 12410–12422. DOI: 10.1021/jacs.3c13123 From NLM.

(7) Kooijmans, S. A.; Vader, P.; van Dommelen, S. M.; van Solinge, W. W.; Schiffelers, R. M. Exosome mimetics: a novel class of drug delivery systems. Int J Nanomedicine 2012, 7, 1525–1541. DOI: 10.2147/IJN.S29661 From NLM Medline.

(8) Offens, A.; Teeuwen, L.; Gucluler Akpinar, G.; Steiner, L.; Kooijmans, S.; Mamand, D.; Weissinger, H.; Käll, A.; Eldh, M.; Wiklander, O. P. B.; et al. A fusion protein that targets antigen-loaded extracellular vesicles to B cells enhances antigen-specific T cell expansion. J Control Release 2025, 382, 113665. DOI: 10.1016/j.jconrel.2025.113665 From NLM.

(9) Mitchell, M. J.; Billingsley, M. M.; Haley, R. M.; Wechsler, M. E.; Peppas, N. A.; Langer, R. Engineering precision nanoparticles for drug delivery. Nat Rev Drug Discov 2021, 20 (2), 101–124. DOI: 10.1038/s41573-020-0090-8 From NLM.

(10) Samanta, A.; Malle, M. G.; Tsang, E.; Omer, M.; Skaanning, M. K.; Youssef, S.; Kjems, J.; Gothelf, K. V. Bacteriophage-Mimetic DNA Origami Needle for Targeted Membrane Penetration and Cytosolic Cargo Delivery. Advanced Science 2026, 13 (10), e12844. DOI: 10.1002/advs.202512844.

(11) Schaffert, D. H.; Okholm, A. H.; Sørensen, R. S.; Nielsen, J. S.; Tørring, T.; Rosen, C. B.; Kodal, A. L. B.; Mortensen, M. R.; Gothelf, K. V.; Kjems, J. Intracellular Delivery of a Planar DNA Origami Structure by the Transferrin-Receptor Internalization Pathway. Small 2016, 12 (19), 2634–2640. DOI: 10.1002/smll.201503934.

(12) Lener, T.; Gimona, M.; Aigner, L.; Börger, V.; Buzas, E.; Camussi, G.; Chaput, N.; Chatterjee, D.; Court, F. A.; Del Portillo, H. A.; et al. Applying extracellular vesicles based therapeutics in clinical trials -an ISEV position paper. J Extracell Vesicles 2015, 4, 30087. DOI: 10.3402/jev.v4.30087 From NLM.

(13) Hendrix, A.; Lippens, L.; Pinheiro, C.; Théry, C.; Martin-Jaular, L.; Lötvall, J.; Lässer, C.; Hill, A. F.; Witwer, K. W. Extracellular vesicle analysis. Nat Rev Methods Primers 2023, 3. DOI: 10.1038/s43586-023-00240-z From NLM.

(14) Han, C.; Kang, H.; Yi, J.; Kang, M.; Lee, H.; Kwon, Y.; Jung, J.; Lee, J.; Park, J. Single-vesicle imaging and co-localization analysis for tetraspanin profiling of individual extracellular vesicles. J Extracell Vesicles 2021, 10 (3), e12047. DOI: 10.1002/jev2.12047 From NLM Medline.

(15) Schurz, M.; Danmayr, J.; Jaritsch, M.; Klinglmayr, E.; Benirschke, H. M.; Matea, C. T.; Zimmerebner, P.; Rauter, J.; Wolf, M.; Gomes, F. G.; et al. EVAnalyzer: High content imaging for rigorous characterisation of single extracellular vesicles using standard laboratory equipment and a new open-source ImageJ/Fiji plugin. J Extracell Vesicles 2022, 11 (12), e12282. DOI: 10.1002/jev2.12282 From NLM Medline.

(16) Daaboul, G. G.; Gagni, P.; Benussi, L.; Bettotti, P.; Ciani, M.; Cretich, M.; Freedman, D. S.; Ghidoni, R.; Ozkumur, A. Y.; Piotto, C.; et al. Digital Detection of Exosomes by Interferometric Imaging. Sci Rep 2016, 6, 37246. DOI: 10.1038/srep37246 From NLM Medline.

(17) Deng, F.; Ratri, A.; Deighan, C.; Daaboul, G.; Geiger, P. C.; Christenson, L. K. Single-Particle Interferometric Reflectance Imaging Characterization of Individual Extracellular Vesicles and Population Dynamics. J Vis Exp 2022, (179). DOI: 10.3791/62988 From NLM.

(18) Gudbergsson, J. M.; Malle, M. G.; Jensen, J. B.; Truelsen, E. N.; Hemmingsen, J. K.; Nelson, S.; Kjems, J.; Hansen, A. S.; Etzerodt, A.; Bohn, A. B. Dedicated nanoparticle flow cytometry for single extracellular vesicle phenotyping: Performance of the CytoFLEX Nano. bioRxiv 2025, 2025.2012.2015.694348. DOI: 10.64898/2025.12.15.694348.

(19) Münter, R.; Larsen, J. B.; Andresen, T. L. The vast majority of nucleic acid-loaded lipid nanoparticles contain cargo. J Colloid Interface Sci 2024, 674, 139–144. DOI: 10.1016/j.jcis.2024.06.158 From NLM.

(20) Sjöberg, M.; Olsén, E.; Mapar, M.; Parkkila, P.; Niederkofler, S.; Mohammadi, S.; Jing, Y.; Emilsson, G.; Lindfors, L.; Agnarsson, B.; et al. Multiparametric functional characterization of individual lipid nanoparticles using surface-sensitive light-scattering microscopy. Proceedings of the National Academy of Sciences 2025, 122 (21), e2426601122. DOI: doi:10.1073/pnas.2426601122.

(21) Bro/chner, B. V.; Zhang, X.; Nielsen, J.; Kjems, J.; Otzen, D. E.; Malle, M. G. Single-vesicle Tracking of alpha-Synuclein Oligomers Reveals Pore Formation by a Three-Stage Model. ACS Nano 2025, 19 (36), 32108–32122. DOI: 10.1021/acsnano.5c04005 From NLM Medline.

(22) Zhang, X.; Malle, M. G.; Thomsen, R. P.; Sorensen, R. S.; Sorensen, E. W.; Hatzakis, N. S.; Kjems, J. Deconvoluting the Effect of Cell-Penetrating Peptides for Enhanced and Controlled Insertion of Large-Scale DNA Nanopores. ACS Appl Mater Interfaces 2024, 16 (15), 18422–18433. DOI: 10.1021/acsami.3c18636 From NLM Medline.

(23) Loffler, P. M. G.; Ries, O.; Rabe, A.; Okholm, A. H.; Thomsen, R. P.; Kjems, J.; Vogel, S. A DNA-Programmed Liposome Fusion Cascade. Angew Chem Int Ed Engl 2017, 56 (43), 13228–13231. DOI: 10.1002/anie.201703243 From NLM Medline.

(24) Kosmidis, E.; Shuttle, C. G.; Preobraschenski, J.; Ganzella, M.; Johnson, P. J.; Veshaguri, S.; Holmkvist, J.; Møller, M. P.; Marantos, O.; Marcoline, F.; et al. Regulation of the mammalian-brain V-ATPase through ultraslow mode-switching. Nature 2022, 611 (7937), 827–834. DOI: 10.1038/s41586-022-05472-9.

(25) Schmidt, S. G.; Malle, M. G.; Nielsen, A. K.; Bohr, S. S.; Pugh, C. F.; Nielsen, J. C.; Poulsen, I. H.; Rand, K. D.; Hatzakis, N. S.; Loland, C. J. The dopamine transporter antiports potassium to increase the uptake of dopamine. Nat Commun 2022, 13 (1), 2446. DOI: 10.1038/s41467-022-30154-5 From NLM.

(26) Malle, M. G.; Loffler, P. M. G.; Bohr, S. S.; Sletfjerding, M. B.; Risgaard, N. A.; Jensen, S. B.; Zhang, M.; Hedegard, P.; Vogel, S.; Hatzakis, N. S. Single-particle combinatorial multiplexed liposome fusion mediated by DNA. Nat Chem 2022, 14 (5), 558–565. DOI: 10.1038/s41557-022-00912-5 From NLM Medline.

(27) Kaestel-Hansen, J.; de Sautu, M.; Saminathan, A.; Scanavachi, G.; Bango Da Cunha Correia, R. F.; Juma Nielsen, A.; Bleshoy, S. V.; Tsolakidis, K.; Boomsma, W.; Kirchhausen, T.; et al. Deep learning-assisted analysis of single-particle tracking for automated correlation between diffusion and function. Nat Methods 2025, 22 (5), 1091–1100. DOI: 10.1038/s41592-025-02665-8 From NLM Medline.

(28) Pinholt, H. D.; Bohr, S. S.; Iversen, J. F.; Boomsma, W.; Hatzakis, N. S. Single-particle diffusional fingerprinting: A machine-learning framework for quantitative analysis of heterogeneous diffusion. Proc Natl Acad Sci U S A 2021, 118 (31). DOI: 10.1073/pnas.2104624118 From NLM Medline.

(29) Seckler, H.; Szwabinski, J.; Metzler, R. Machine-Learning Solutions for the Analysis of Single-Particle Diffusion Trajectories. J Phys Chem Lett 2023, 14 (35), 7910–7923. DOI: 10.1021/acs.jpclett.3c01351 From NLM PubMed-not-MEDLINE.

(30) Brøchner, B. H.; Song, P.; Yan, Y.; Weissinger, H.; Sørensen, E. A.; Kjems, J.; Malle, M. G. Recipient cell identity governs intracellular transport and membrane interactions of extracellular vesicles across species. bioRxiv 2026, 2026.2006.2003.729830. DOI: 10.64898/2026.06.03.729830.

(31) Reinhardt, S. C. M.; Masullo, L. A.; Baudrexel, I.; Steen, P. R.; Kowalewski, R.; Eklund, A. S.; Strauss, S.; Unterauer, E. M.; Schlichthaerle, T.; Strauss, M. T.; et al. Ångström-resolution fluorescence microscopy. Nature 2023, 617 (7962), 711–716. DOI: 10.1038/s41586-023-05925-9 From NLM.

(32) Ha, T.; Rasnik, I.; Cheng, W.; Babcock, H. P.; Gauss, G. H.; Lohman, T. M.; Chu, S. Initiation and re-initiation of DNA unwinding by the Escherichia coli Rep helicase. Nature 2002, 419 (6907), 638–641. DOI: 10.1038/nature01083.

(33) Roy, R.; Hohng, S.; Ha, T. A practical guide to single-molecule FRET. Nature Methods 2008, 5 (6), 507–516. DOI: 10.1038/nmeth.1208.

(34) Weydert, S.; Zürcher, S.; Tanner, S.; Zhang, N.; Ritter, R.; Peter, T.; Aebersold, M. J.; Thompson-Steckel, G.; Forró, C.; Rottmar, M.; et al. Easy to Apply Polyoxazoline-Based Coating for Precise and Long-Term Control of Neural Patterns. Langmuir 2017, 33 (35), 8594–8605. DOI: 10.1021/acs.langmuir.7b01437 (accessed 10/5/2026).

(35) Blans, K.; Hansen, M. S.; Sørensen, L. V.; Hvam, M. L.; Howard, K. A.; Möller, A.; Wiking, L.; Larsen, L. B.; Rasmussen, J. T. Pellet-free isolation of human and bovine milk extracellular vesicles by size-exclusion chromatography. J Extracell Vesicles 2017, 6 (1), 1294340. DOI: 10.1080/20013078.2017.1294340 From NLM.

(36) Shahinian, S.; Silvius, J. R. Doubly-lipid-modified protein sequence motifs exhibit long-lived anchorage to lipid bilayer membranes. Biochemistry 1995, 34 (11), 3813–3822. DOI: 10.1021/bi00011a039 PubMed.

(37) Hatzakis, N. S.; Bhatia, V. K.; Larsen, J.; Madsen, K. L.; Bolinger, P.-Y.; Kunding, A. H.; Castillo, J.; Gether, U.; Hedegård, P.; Stamou, D. How curved membranes recruit amphipathic helices and protein anchoring motifs. Nature Chemical Biology 2009, 5 (11), 835–841. DOI: 10.1038/nchembio.213.

(38) Collot, M.; Ashokkumar, P.; Anton, H.; Boutant, E.; Faklaris, O.; Galli, T.; Mély, Y.; Danglot, L.; Klymchenko, A. S. MemBright: A Family of Fluorescent Membrane Probes for Advanced Cellular Imaging and Neuroscience. Cell Chem Biol 2019, 26 (4), 600–614.e607. DOI: 10.1016/j.chembiol.2019.01.009 From NLM.

(39) Zheng, W.; Schürz, M.; Wiklander, R. J.; Gustafsson, O.; Gupta, D.; Slovak, R.; Traista, A.; Coluzzi, A.; Roudi, S.; Barone, A.; et al. Surface display of functional moieties on extracellular vesicles using lipid anchors. Journal of Controlled Release 2023, 357, 630–640. DOI: 10.1016/j.jconrel.2023.04.033.

(40) Breuer, A.; Kyriakakis, G.; Dreisler, M. W.; Schulz, F. H.; Bolis, G.; Margaritaki, S.; Papageorgiou, V.; Spacho, N.; Hatzakis, N. S. Tuning siRNA packing order in lipid nanoparticles modulates oligonucleotide functional delivery. bioRxiv 2026, 2026.2002.2006.704289. DOI: 10.64898/2026.02.06.704289.

(41) van der Wel, C.; Allan, D.; Keim, N.; Caswell, T.; Verweij, R. W. soft-matter/trackpy: v0.7. Zenodo 2025. DOI: 10.5281/zenodo.1213240.

(42) Crocker, J. C.; Grier, D. G. Methods of Digital Video Microscopy for Colloidal Studies. Journal of Colloid and Interface Science 1996, 179 (1), 298–310. DOI: 10.1006/jcis.1996.0217.

(43) Tsekouras, K.; Custer, T. C.; Jashnsaz, H.; Walter, N. G.; Pressé, S. A novel method to accurately locate and count large numbers of steps by photobleaching. Mol Biol Cell 2016, 27 (22), 3601–3615. DOI: 10.1091/mbc.E16-06-0404 From NLM.

(44) Hummert, J.; Yserentant, K.; Fink, T.; Euchner, J.; Ho, Y. X.; Tashev, S. A.; Herten, D. P. Photobleaching step analysis for robust determination of protein complex stoichiometries. Mol Biol Cell 2021, 32 (21), ar35. DOI: 10.1091/mbc.E20-09-0568 From NLM.

(45) Andersen, V. L.; Vinther, M.; Kumar, R.; Ries, A.; Wengel, J.; Nielsen, J. S.; Kjems, J. A self-assembled, modular nucleic acid-based nanoscaffold for multivalent theranostic medicine. Theranostics 2019, 9 (9), 2662–2677. DOI: 10.7150/thno.32060 From NLM.

(46) Allan, D. B.; Caswell, T.; Keim, N. C.; van der Wel, C. M.; Verweij, R. W. soft-matter/trackpy: v0.6.1; Zenodo, 2023. DOI: 10.5281/zenodo.7670439.

(47) Metzler, R.; Jeon, J. H.; Cherstvy, A. G.; Barkai, E. Anomalous diffusion models and their properties: non-stationarity, non-ergodicity, and ageing at the centenary of single particle tracking. Phys Chem Chem Phys 2014, 16 (44), 24128–24164. DOI: 10.1039/c4cp03465a From NLM.

(48) Saxton, M. J. Lateral diffusion in an archipelago. Single-particle diffusion. Biophysical Journal 1993, 64 (6), 1766–1780. DOI: 10.1016/S0006-3495(93)81548-0 (accessed 2026/10/13).

(49) Mizrak, A.; Kæstel-Hansen, J.; Matthias, J.; Harper, J. W.; Hatzakis, N. S.; Farese, R. V., Jr.; Walther, T. C. Membrane bridges and nanodomain partitioning govern membrane protein targeting to lipid droplets. Nat Cell Biol 2026, 28 (6), 1235–1243. DOI: 10.1038/s41556-026-01963-3 From NLM.

(50) Chandradoss, S. D.; Haagsma, A. C.; Lee, Y. K.; Hwang, J. H.; Nam, J. M.; Joo, C. Surface passivation for single-molecule protein studies. J Vis Exp 2014, (86). DOI: 10.3791/50549 From NLM.

(51) Schmidt, H. G. Safe Piranhas: A Review of Methods and Protocols. ACS Chemical Health & Safety 2022, 29 (1), 54–61. DOI: 10.1021/acs.chas.1c00094 (accessed 10/8/2026).

(52) Linkert, M.; Rueden, C. T.; Allan, C.; Burel, J. M.; Moore, W.; Patterson, A.; Loranger, B.; Moore, J.; Neves, C.; Macdonald, D.; et al. Metadata matters: access to image data in the real world. J Cell Biol 2010, 189 (5), 777–782. DOI: 10.1083/jcb.201004104 From NLM Medline.

(53) Hemmingsen, J. K.; Johansen, J. E.; Zippor, M.; Whitehead, B.; Boysen, A. T.; Weissinger, H.; Malle, M. G.; Howard, K. A.; Gopala, S.; Nejsum, P.; et al. Extracellular Vesicle-Associated Syndecan-1 Differentiates Pediatric Brain Tumor Patients with High-Grade from Low-Grade Pilocytic Astrocytoma. medRxiv 2026, 2026.2001.2022.26344286. DOI: 10.64898/2026.01.22.26344286.

(54) Sun, S.; Cox-Vázquez, S. J.; Cho, N. J.; Bazan, G. C.; Groves, J. T. Direct imaging with multidimensional labelling and high-content analysis allows quantitative categorization and characterizations of individual small extracellular vesicles and nanoparticles (sEVPs). J Extracell Vesicles 2024, 13 (12), e12520. DOI: 10.1002/jev2.12520 From NLM.

(55) Weissinger, H.; Bobbili, M. R.; Yan, Y.; Gockert, M.; Arcalis, E.; Grillari, J.; Malle, M. G.; Kjems, J. Native extracellular vesicles display surface bound RNAs that are co-delivered to cells. bioRxiv 2025, 2025.2012.2017.694909. DOI: 10.64898/2025.12.17.694909.

(56) Aliakbarinodehi, N.; Niederkofler, S.; Emilsson, G.; Parkkila, P.; Olsén, E.; Jing, Y.; Sjöberg, M.; Agnarsson, B. r.; Lindfors, L.; Höök, F. Time-Resolved Inspection of Ionizable Lipid-Facilitated Lipid Nanoparticle Disintegration and Cargo Release at an Early Endosomal Membrane Mimic. ACS Nano 2024, 18 (34), 22989–23000. DOI: 10.1021/acsnano.4c04519 (accessed 10/9/2026).

(57) Jaqaman, K.; Loerke, D.; Mettlen, M.; Kuwata, H.; Grinstein, S.; Schmid, S. L.; Danuser, G. Robust single-particle tracking in live-cell time-lapse sequences. Nat Methods 2008, 5 (8), 695–702. DOI: 10.1038/nmeth.1237 From NLM.

(58) Johnson, C.; Exell, J.; Lin, Y.; Aguilar, J.; Welsher, K. D. Capturing the start point of the virus-cell interaction with high-speed 3D single-virus tracking. Nat Methods 2022, 19 (12), 1642–1652. DOI: 10.1038/s41592-022-01672-3 From NLM.

(59) Alexandre, L.; D’Arrigo, D.; Kuszla, N.; Andrade, A. C.; Silva, A. K. A.; Schietroma, C.; Gazeau, F.; Lubart, Q.; Mangenot, S. p. Illuminating Extracellular Vesicles Biology with Super-Resolution Microscopy: Insights into Morphology and Composition. ACS Nano 2025, 19 (27), 24148–24173. DOI: 10.1021/acsnano.5c00380 (accessed 9/22/2026).

