## Supplementary Information for "Molecular Single-vesicle Analysis and Integrated Characterization (MOSAIC) as a versatile imaging platform"

* To whom correspondence should be addressed at jk@mbg.au.dk (J.K) or malle@inano.au.dk (M.G.M).

### Table of contents:


Supplementary Figure S1: Additional data on the sensitivity of nanoparticle flow cytometry, and on membrane dyes measured by TIRF microscopy.

Supplementary Figure S2: Estimation of fluorophore numbers per liposome

Supplementary Note 1: Theoretical estimation of lipid and fluorophore numbers per liposome

Supplementary Figure S3: Membrane and RNA intensities of LNPs.

Supplementary Figure S4: Distributions and two-component Gaussian mixture model of RNA intensities in LNPs.

Supplementary Figure S5: LNP subpopulations with and without RNA.

Supplementary Figure S6: Percentages of RNA-negative LNPs.

Supplementary Figure S7: Additional output of MOSAIC mode 3.

Supplementary Figure S8: Additional output of MOSAIC mode 3.

Supplementary Figure S9: Exemplary color-coding of tracks according to track duration.

Supplementary Note 2: Implementation rationale for MOSAIC modules

Supplementary Note 3: Step-by-step user guide for MOSAIC Mode 1

Supplementary Note 4: Step-by-step user guide for MOSAIC Mode 2

Supplementary Note 5: Step-by-step user guide for MOSAIC Mode 3

Supplementary Note 6: Extended functionality in MOSAIC

Supplementary Note 7: Mode 3: Computation of the features and biophysical interpretation

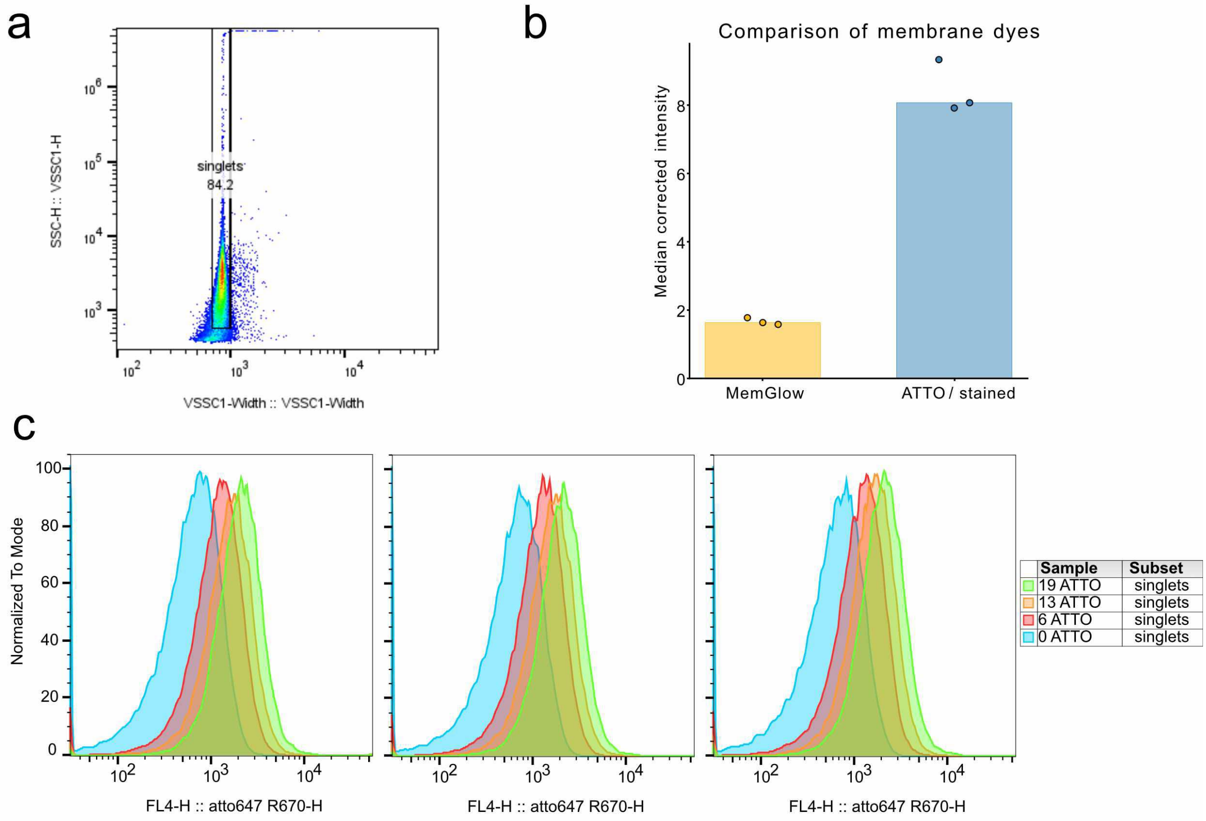


**SI Figure 1: Additional data on the sensitivity of nanoparticle flow cytometry, and on membrane dyes measured by TIRF microscopy** a: Gating strategy for flow cytometry data. All downstream analysis was performed on singlet populations. b: Quantification of the corrected median intensity of spots for the membrane dyes MemGlow and DOPE-ATTO 488. Bars represent the mean of three technical replicates. Each data point represents the median intensity of a populations as shown in Figure 2d. c: technical replicates of liposomes with different numbers of fluorophores as shown in Figure 2e.

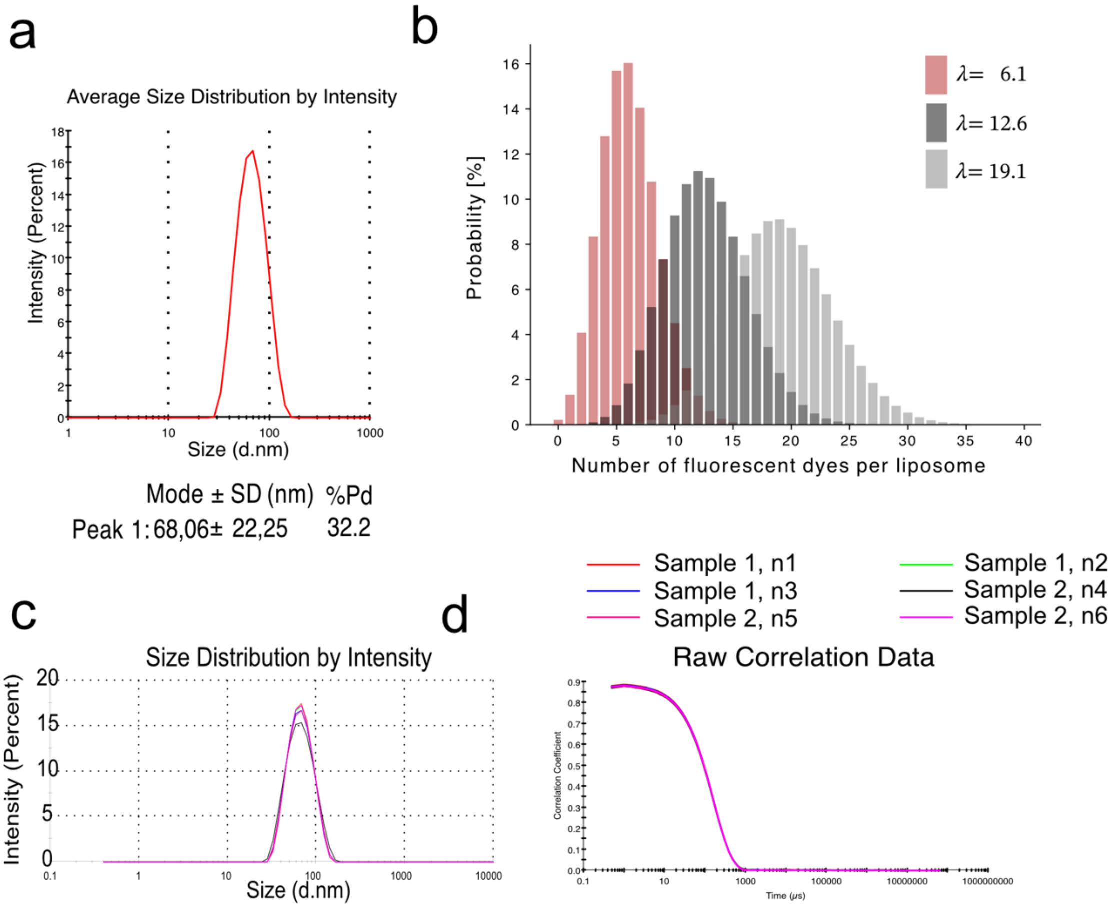


**SI Figure 2: Estimation of fluorophore numbers per liposome.** a: Average size distribution by intensity measured using Dynamic light scattering (DLS). b: Theoretical distribution of fluorophores per liposome assuming a Poisson distribution of lipid incorporation. c: Individual DLS size measurements for six technical and two biological replicates. d: Correlation functions from six technical and two biological replicates showing highly overlapping decay profiles.

#### SI note 1 – Theoretical estimation of lipid and fluorophore numbers per liposome

The number of lipids and fluorescent ATTO 655-DOPE molecules per liposome was estimated from vesicle geometry and the nominal lipid composition. Calculations were performed for unilamellar liposomes with a diameter of 68 nm. Because the membrane is dominated by DOPC, the molecular area per lipid was approximated by the experimentally determined area of DOPC.

##### Estimation of the total number of lipids per liposome

A vesicle diameter of 68 nm corresponds to an outer radius, $R_{outer}$, of 34 nm. Assuming a bilayer thickness of 4 nm, the inner radius, $R_{inner}$, was taken as 30 nm. The combined surface area of the outer and inner leaflets was calculated as:

$$A_{total} = 4\pi R_{outer}^2 + 4\pi R_{inner}^2$$

$$A_{total} = 4\pi(34 \text{ nm})^2 + 4\pi(30 \text{ nm})^2 = 25836.5 \text{ nm}^2$$

For DOPC, an area per lipid of $67.4 \pm 1.0 \text{ Å}^2$ was assumed[1]. From this, the total number of lipids was calculated as:

$$N_{lipids} = \frac{4\pi R_{outer}^2 + 4\pi R_{inner}^2}{A_{lipid\ head}} = 38333.0$$

Propagating only the reported uncertainty in the DOPC molecular area gives an approximate range of 37,773–38,910 lipids per vesicle. However, this estimate does not include additional uncertainty arising from vesicle-size heterogeneity, bilayer thickness, or small differences in molecular area between DOPC, DOPG and ATTO 655-DOPE.

#### Expected number of fluorescent lipids per liposome

For a fluorescent lipid mole fraction f, the expected number of fluorescent lipids per liposome is:

$$\lambda = N_{lipids} \times f$$

| ATTO 655-DOPE dye | Mole fraction, f | Expected value, λ | Approx. dyes/liposome |
| --- | --- | --- | --- |
| 0.05% | 0.00050 | 19.16651 | 19 |
| 0.033% | 0.00033 | 12.64990 | 13 |
| 0.016% | 0.00016 | 6.13328 | 6 |

Accordingly, the 0.016 mol% ATTO 655-DOPE formulation has an expected mean of $\lambda = 6.13328$ fluorescent lipids per liposome.

From this, the probability that a liposome contains k fluorescent lipids is given as:

$$p(k) = \frac{e^{-\lambda} \cdot \lambda^k}{k!},$$

As example, the probability for a liposome expected to contain 6.13328 fluorescent dyes is therefore:

$$p(6) = \frac{e^{-6.13328} \cdot 6.13328^{6}}{6!} = 16.0389\ \%,$$

The full calculated probability distribution in shown in Supplementary Figure S2b.

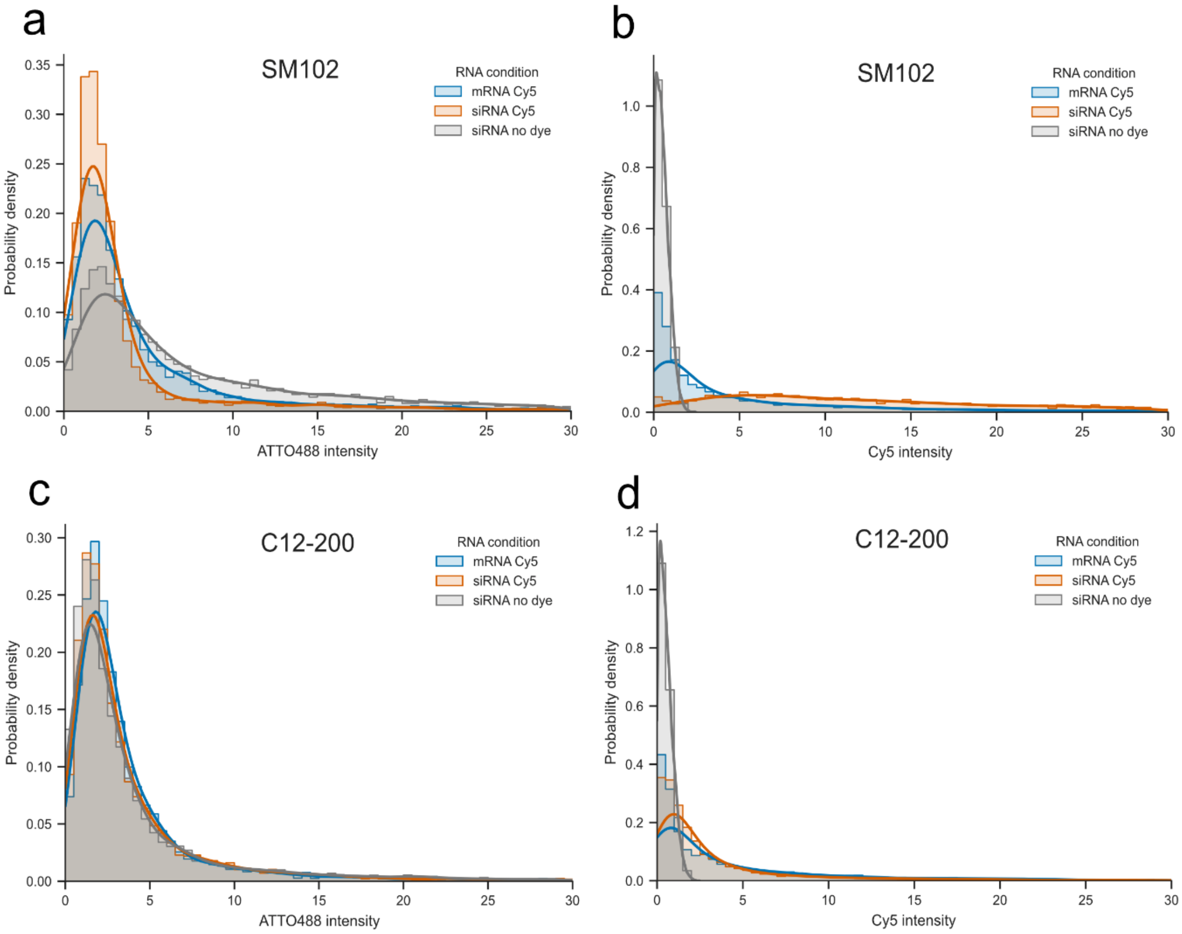


**SI Figure 3: Membrane and RNA intensities of LNPs.** LNPs were formulated using either SM-102 (a, c) or C12-200 (b, d) as the ionizable lipid, incorporating ATTO 488-DOPE for particle detection and encapsulating Cy5-labelled mRNA (a, b) or siRNA (c, d), with unlabeled siRNA serving as a negative control. This enabled detection of individual LNPs in the membrane channel and co-localization of encapsulated RNA fluorescence in the Cy5 channel for encapsulation quantification. The ATTO 488-DOPE signal used for particle detection (a, c) shows little variation upon RNA encapsulation. The quantified RNA signal shows a right-shifted intensity profile for fluorescent siRNA and mRNA suggesting strong encapsulation (b, d) compared to background intensity quantified from the unlabeled RNA control. The intensity for siRNA in C12-200 LNPs show the largest rightward shift, corresponding to increased encapsulation.

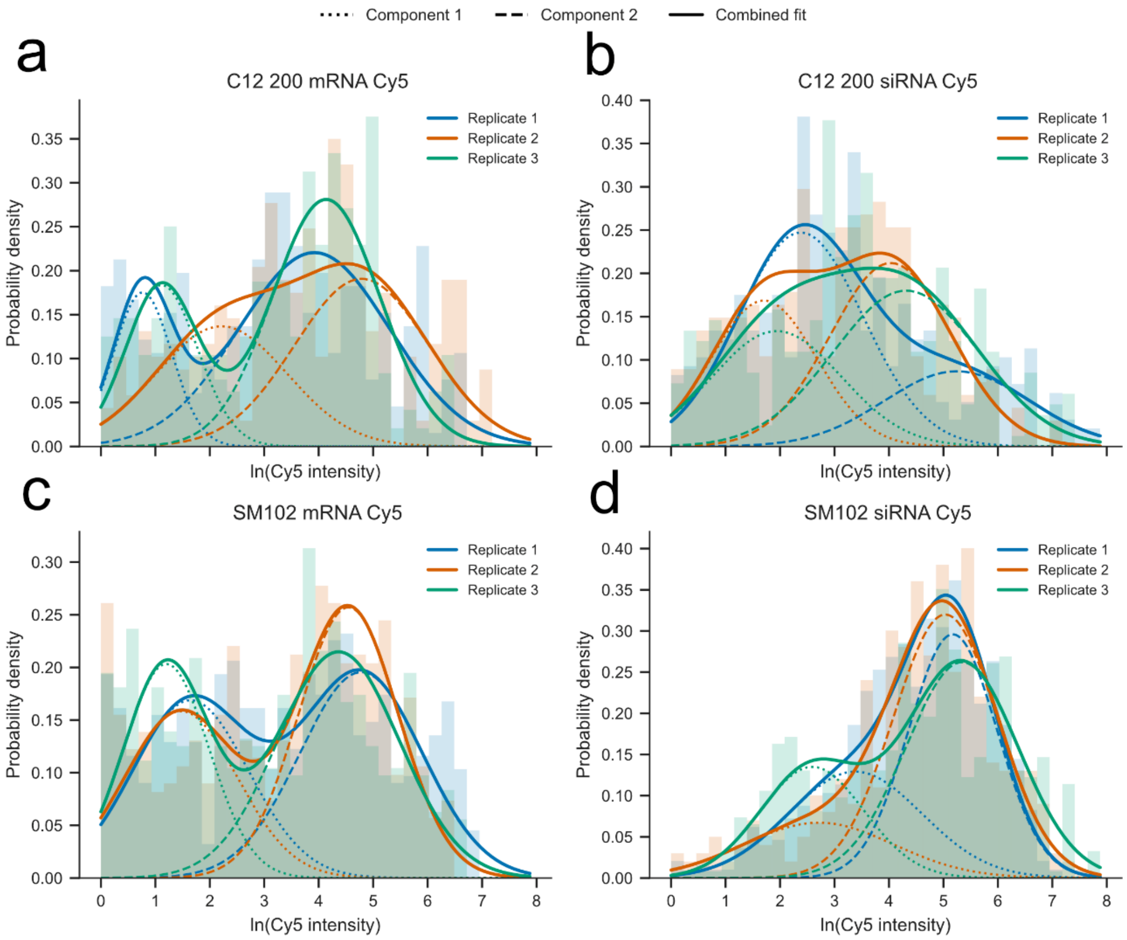


**SI Figure 4: Distributions and two-component Gaussian mixture model of RNA intensities in LNPs.** To classify and quantify RNA encapsulation in intrinsically heterogeneous LNP populations across lipid formulations and RNA sequences, single-vesicle RNA fluorescence intensity distributions were fitted with a two-component Gaussian mixture model for each of the three replicates. This enabled the distinction and quantification of RNA-positive (right-shifted, high-intensity) and RNA-negative (left-shifted, low-intensity) particle populations. This analysis was performed for LNPs formulated with C12-200 as the ionizable lipid and encapsulating (a) mRNA or (b) siRNA, and for LNPs formulated with SM-102 and encapsulating (c) mRNA or (d) siRNA.

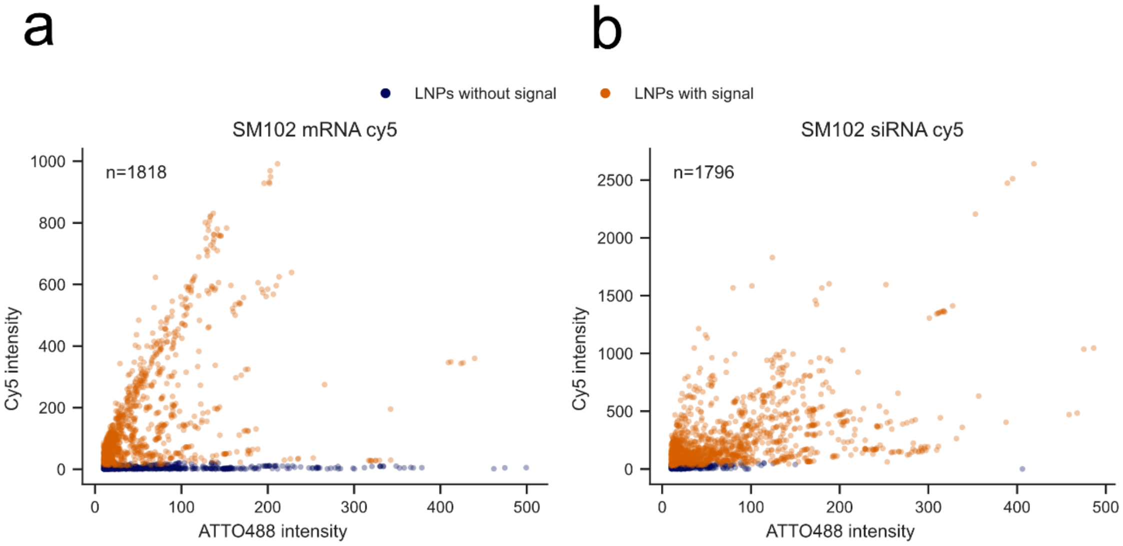


**SI Figure 5: LNP subpopulations with and without RNA.** Two-component Gaussian mixture models distinguish and quantify RNA-positive (orange) and RNA-negative (dark blue) subpopulations of SM102 LNPs formulated with mRNA (a) or siRNA (b).

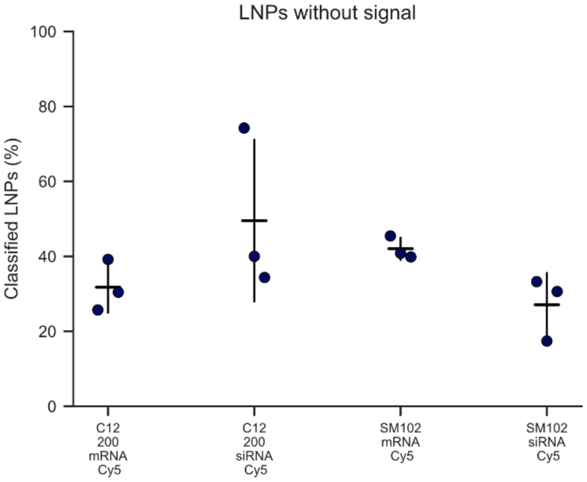


**SI Figure 6: Percentages of RNA-negative LNPs.** Percentages were determined at the single-particle level using the two-component Gaussian mixture model analysis presented in Supplementary Figure S4.

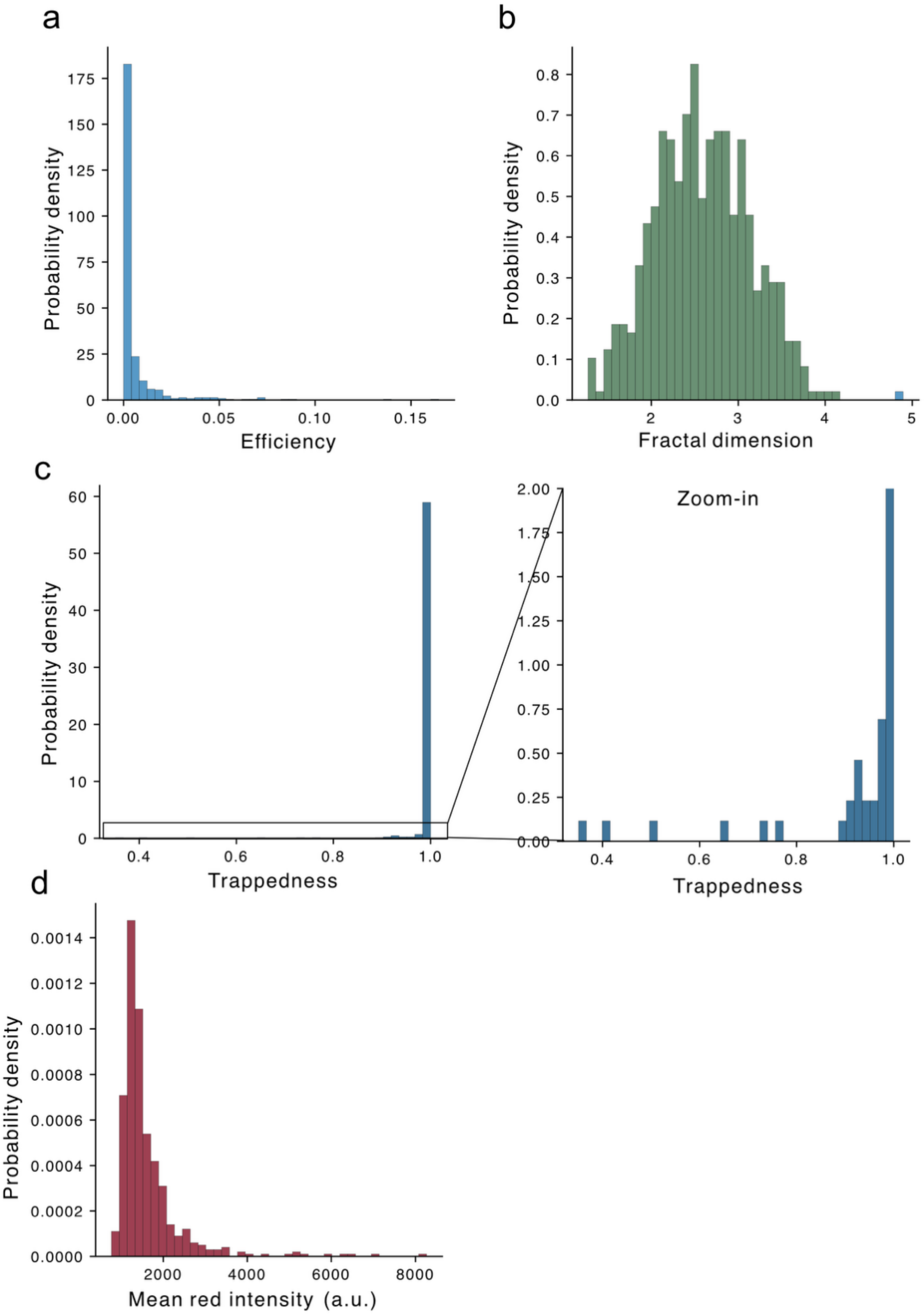


**SI Figure 7: Additional output analysis implemented for MOSAIC mode 3.** a: The efficiency with which the maximum displacement is explored. b: Fractal dimension describing the area explored in the track. c: Trappedness, describing the spatial confinement of a particle. d: Fluorescence intensity of the tracked particles.

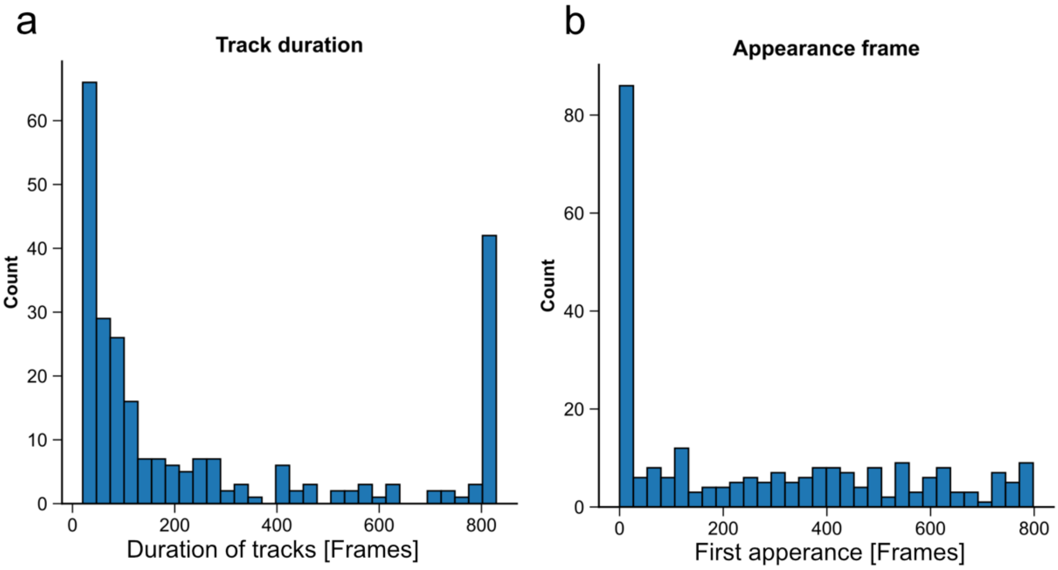


**SI Figure 8: Additional output of MOSAIC mode 3.** a: Track duration, defined as the number of frames in which a particle was detected. b: Appearance defined as the frame in which a particle was first detected.

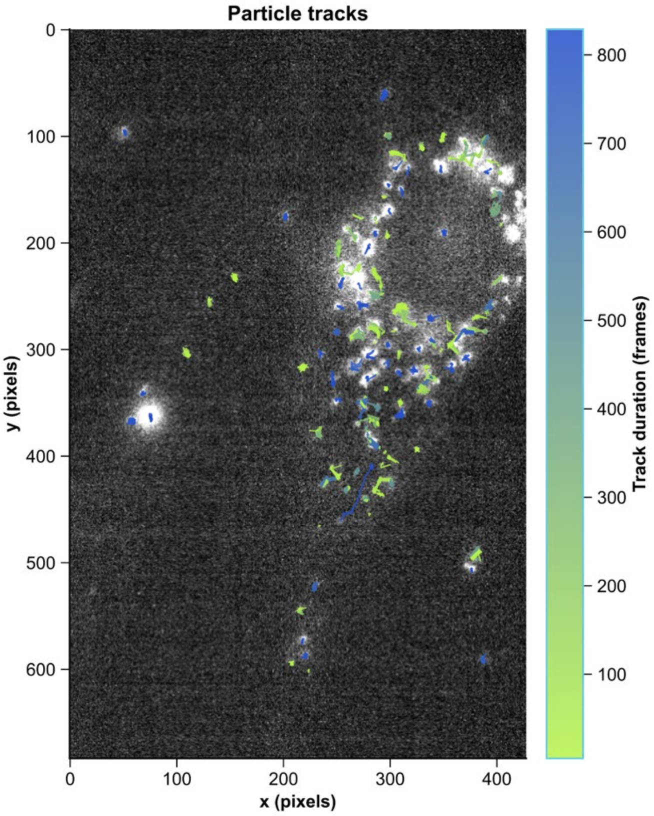


**SI Figure 9: Representative color-coding of tracks according to track duration.**

### SI note 2 – Implementation rationale for MOSAIC modules

These notes are written to guide researchers to use MOSAIC for single-particle analysis. All software is implemented using the current Python versions (3.11 and above). The MOSAIC software is available at https://github.com/Malle-Lab/MOSAIC.

**Spot detection method in mode 1 and 2:**

For the localization of immobilized particles where size and intensity differ, the module relies on the `blob_log` function for detection of the local intensity maxima (skimage 0.26.0). Because there are several hyperparameters here, we have decided to use a commonly applicable set of detection parameters for the number of LoG-spaces and the sigmas for the different LoG-spaces. This is followed by a filtering parameter selected using “threshold” which according to the SciKit-image documentation is the intensity of the spot in the given LoG-space. Empirically, we have found that the threshold approaching 0 allows for relatively more spots to be detected, largely fitting the exponential distribution of fluorescence image intensities with the majority of pixels being darker. This exponential relationship in the pixel intensity, and therefore detection of local maxima is inverted, by using a simple negative exponential function to convert a more intuitive “sensitivity” in comparison to the LoG-space intensity threshold.

**Mode 2**

In mode 2, the same detection method is used for spot identification and intensity extraction of nanoparticles. However, studying particles over time will result in drift, which is why the module incorporates use of the Trackpy-module[2] for coarse grain particle identification and linking to obtain a mean displacement value for the entire field-of-view (FOV) which is then in turn offset by applying a buffer around the recorded image stack.

**Mode 3**

For tracking of moving particles such as in live-cell imaging, MOSAIC provides a starting point for hyperparameters passed to Trackpy. Notable here is the threshold, that we define as an intensity exceeding the mean intensity by a given factor, which is referred to as “mean multiplier”. This value is then passed as the threshold value to Trackpy, making the thresholding directly reliant on the intensities and signal-to-noise ratio of the video rather than a fixed intensity value. While this is merely a wrapper, MOSAIC includes an interactive preview of pre-selected hyperparameters updating upon change as well as automatic plotting of tracks as an overlay to the image.

##### Processing parameters implementation rationale

MOSAIC introduces a dedicated parameter object that automatically captures and serializes its state during execution. Upon completing a dataset treatment run, the parameter object is saved and exported to a JSON file saved directly with the output files (such as the CSV exports). By keeping configuration records alongside the results, researchers can reliably reproduce experiments and verify parameter settings. Importantly, ensuring reproducibility in data processing requires accurate tracking of configuration parameters and use of exactly same configuration parameters for data that should be compared.

### SI note 3 – Step-by-step user guide for MOSAIC Mode 1

This section provides a step-by-step workflow for reproducing the colocalization analyses described in the manuscript. In this user guide, we will use TIRF images of lipid nanoparticles (LNPs) encapsulating a fluorophore-labelled siRNA payload. MOSAIC is used in this example to analyze the images and estimate how many LNPs carry the payload.

The guide covers four main steps:

1. Import MOSAIC and load a dataset.
2. Configure the processing parameters
3. Run the analysis
4. Load the output CSV files to inspect the results.

#### Step 1: Import MOSAIC and load a dataset

MOSAIC handles different tasks by using functions from different modules.

By importing mosaic with `import mosaic` we make these modules and functions available. Here, we use the function `read_colocalization` from the `oni` module which uses the folder location (called a *path*) to then find, order, and stitch together the images into an image stack. Other microscopes may require other functions to read the data from proprietary formats.

To check that the image data is loaded correctly, it can be helpful to print the image stack’s shape. The values describe the positions, timepoints, channels and dimensions (in pixels) (`p, t, c, y, x`) for the image stack. To interact with the image stack and the MOSAIC functions, the `app` module provides functions to inspect the images and parameters. The function `preview_image` automatically plots all the channels available to give a quick preview of which channels to use for the analysis. This is exemplified in the code snippet below:

Input:

```python
# Preview of image data displaying the dimensions and channels
import mosaic

image_sample = mosaic.oni.read_colocalization("Data\\LNP with encapsulated RNA\\data\\SM102_siRNA_cy5_2_4")
print(image_sample.shape) # (p, t, c, y, x)

mosaic.app.preview_image(image_sample)
```

Output:

```
(36, 1, 4, 684, 428)
UserWarning: Input image stack has 36 positions. Previewing the first
position only.
```

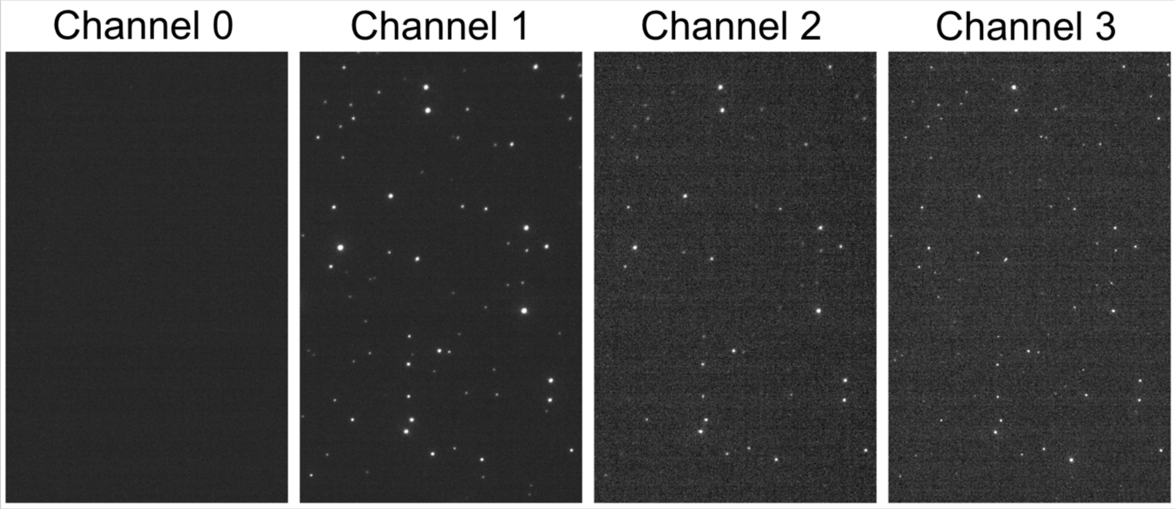


*Code snippet 1: Example of importing and previewing a dataset using MOSAIC*

#### Step 2: Configure the processing parameters

Looking at the output images from code snippet 1, channel 1 represents the siRNA while channel 2 is the lipid component. This information must be passed on to the algorithms that detect the spots.

The next code cell creates a `ProcessingParameters` object which is a bundle of settings used by the algorithm to identify spots on the images. The object allows for advanced users to change all parameters while giving new users a starting point to adjust the pivotal settings using the interactive applications.

To estimate the parameters for the algorithms, we load them into an application, that lets us see and change how the settings affect the spot identification algorithm. This is done by using the app: `mosaic.app.set_parameters(parameters, image_stack)`. For the application to open, we must give it a starting point for the parameters and an image stack to test the parameters.

Input:

```python
# Create parameter object that holds the settings:
processing_parameters = mosaic.utils.ProcessingParameters()

# Use the settings and image to tweak the settings
mosaic.app.set_parameters(parameters=processing_parameters,
                          image_stack=image_sample
                          )
```

Output:

*Adjust processing parameters by setting the values below:*

Detection channel(s)

- 0
- 1
- 2
- 3

Signal intensity channel(s)

- 0
- 1
- 2
- 3

Sensitivity 4.00

Inner Size 21

Outer Size 45

Gap Size 5

**Current config**: detection=(0,), signal=(1,), sensitivity=4.00, roi=(21, 45, 5)

```
Localizing on image with shape (684, 428)
c:\Users\au640789\Downloads\MOSAIC_gh_261202\MOSAIC\mosaic\utils.py:293: UserWarning: No blobs detected in this frame. Try increasing the detection sensitivity.
  warnings.warn("No blobs detected in this frame. Try increasing the detection sensitivity.")
```

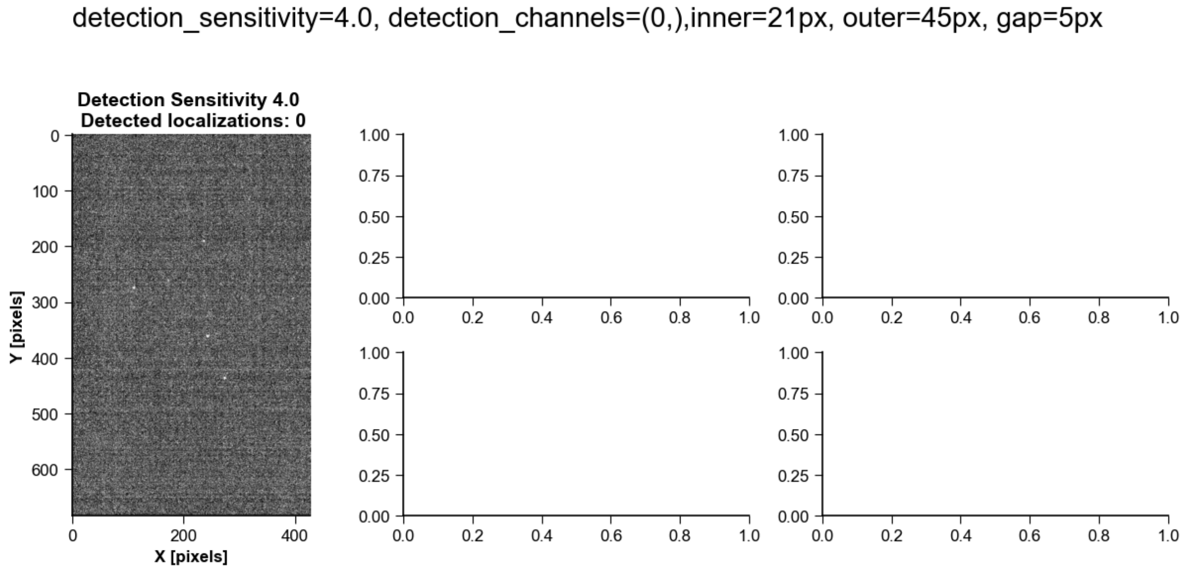

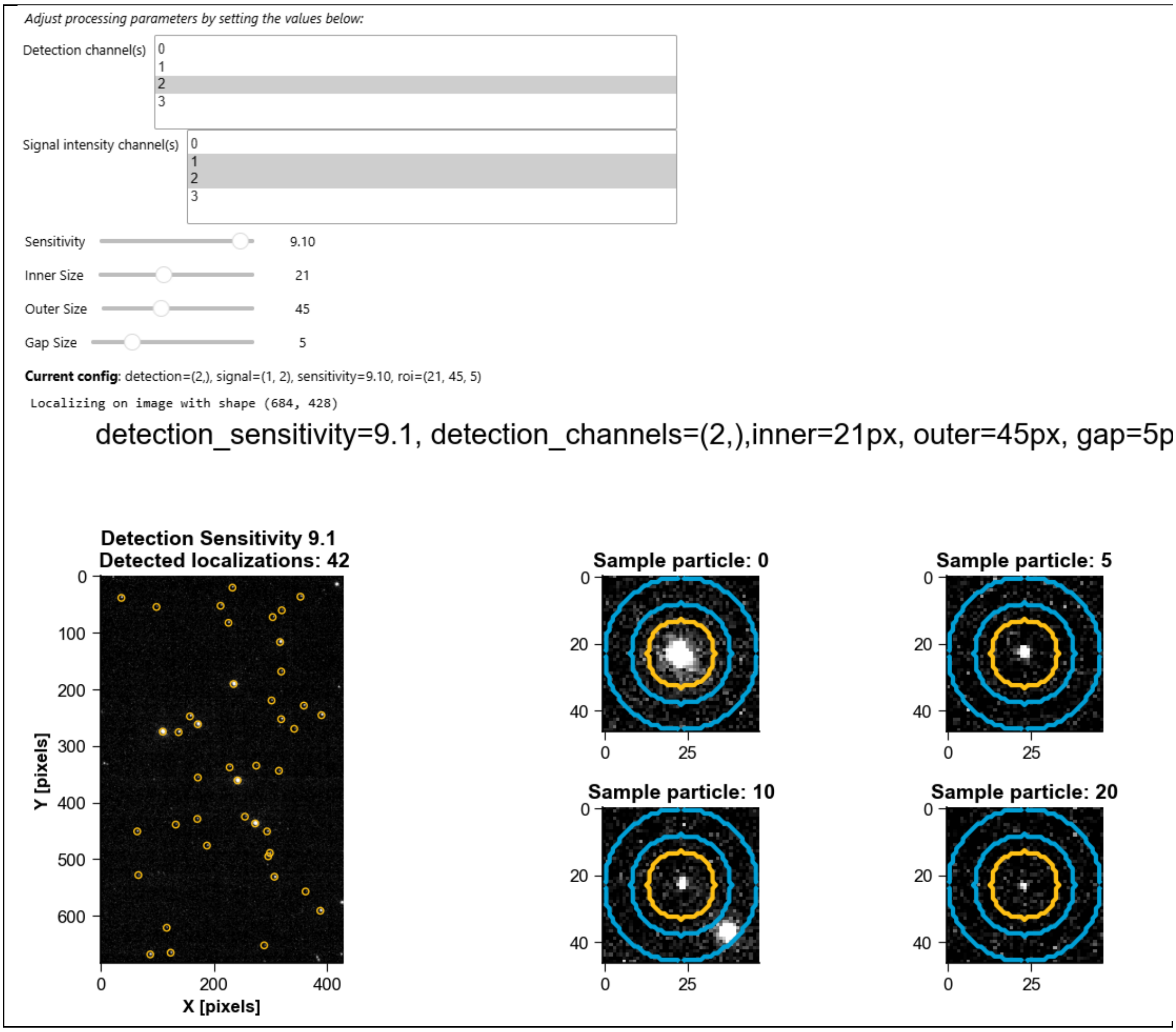


*Code snippet 2: Using the interactive application to set parameters for the image analysis. Adjusting the channel selectors and sliders updates the parameter object passed to the application.*

#### The interactive application enables visual inspection of parameters for convenient tuning

From the default parameters, no spots are detected. The app allows the user to change the following parameters interactively:

- Detection channel(s) (`detection_channels`): The channel, or combination of channels, used to find particles. Choose a channel with clear particle signal. If we want to determine the fraction of LNPs with siRNA, we set the detection channel to 2 which is corresponding to the channel excited with the 488nm laser for imaging the membrane of the LNPs. If we also want to include spots from nonspecific RNA binding, we can select both channels 1 and 2 by pressing `ctrl` and clicking on the channels.
- Signal intensity channel(s) (`intensity_channels`): The channel or channels whose signal will be measured at each detected particle.
- Sensitivity (`detection_sensitivity`): A decimal value between 0.00 and 10.00 (float) that controls how many particles are found. If too many background spots are detected, lower the sensitivity value; if real particles are missed, increase it. This value is passed to the algorithm as a threshold for how bright a spot must be to be detected. If the

threshold is set too high, only the large fraction of particles might be identified or no spots at all. If the sensitivity is too high, noise will be identified as spots and/or the number of spots will trigger a warning.

- Inner size (`inner_size`): The inner size is the diameter in pixels of a typical spot in the image. In this case, we set it to 21 pixels corresponding to approximately 2.5 micometers in diameter from the microscope system used. If this value is too big, spots outside of the location are included in the intensity estimation. If the value is too small, bigger spots will be underestimated and smaller spots might drift out of the region that is being measured.
- Outer size (`outer_size`): Diameter in pixels for the background adjustment of the spot intensity. Since TIRF microscopy is sensitive to surface curvature, the immediate neighborhood is used as background for each spot. If the outer size is too small, the background brightness is more likely to be overestimated. If the outer size is too big, the neighborhood might extend to the edge of the image, causing the spot to be discarded.
- Gap Size (`gap_size`): The pixel gap between the particle region and the background region. Since not all spots are the same diameter, the gap size is set as the buffer between the spot and its immediate environment. Here, we set it to 5. If the gap is too small, the particle intensity will be mistaken as background and the particle intensity will be underestimated.

#### Step 3: Run the analysis

The same set of processing parameters is used, however on multiple folders by doing a for-loop. The folders list contains the input directories to process. The for-loop passes each directory to `mosaic.utils.run_colocalization` together with the shared `processing_parameters` object. Set `output_folder` to the directory where you want MOSAIC to write the results.

For each input folder, MOSAIC reads the TIFF files, detects particles, measures the selected intensity channels, subtracts the local background, and writes the results. Reusing the same parameter object makes the settings consistent across datasets.

Input:

```
folders = ["Data\\LNP with encapsulated RNA\\data\\SM102_siRNA_cy5_2_4"]

output_folder = "Data\\LNP with encapsulated RNA\\data\\SM102_siRNA_cy5_2_4\\output"

for folder in folders
    mosaic.utils.run_colocalization(input_folder=folder,
                          output_folder=output_folder,
                          parameters=processing_parameters
                          )
```

Output:

```
Processing experiment: data
Loaded image stack with shape: (36, 1, 4, 684, 428)
Concatenated time dimension, new shape: (36, 4, 684, 428)
Detection channel shape: (36, 684, 428)
```

```
Localizing on image with shape (36, 684, 428)
100%|██████████| 36/36 [00:08<00:00,  4.27it/s]

Detected 2066 localizations in the detection channel.
Saved localizations to Data\LNP with encapsulated
RNA\data\SM102_siRNA_cy5_2_4\output\data_SM102_siRNA_cy5_2_4_localizatio
ns.csv
Saved parameters to Data\LNP with encapsulated
RNA\data\SM102_siRNA_cy5_2_4\output\data_SM102_siRNA_cy5_2_4_parameters.
json
```

*Code snippet 3: Application of parameters to a data folder results in both a CSV file and a parameter JSON file in the specified output folder.*

#### Step 4: Load the CSV files to inspect the results

As shown in code snippet 3, the output includes two separate files:

- A localization CSV file for each input dataset. Each row represents one detected particle and contains its position and measured background-corrected intensities.
- A JSON file containing the parameter values used for that dataset.

If we read a folder of localization CSV-files, MOSAIC will combine them into one pandas `DataFrame`. Here, we use the `head()` method to print the first 5 rows of data in the `DataFrame`, shown in snippet 4.

Input:

```python
# Show the dataframe head
import mosaic
output_folder = "Data\\LNP with encapsulated
RNA\\data\\SM102_siRNA_cy5_2_4\\output"

localization_data = mosaic.utils.read_localizations(output_folder)
print(localization_data.head())
```

Output:

```
Found 1 localization files in Data\LNP with encapsulated
RNA\data\SM102_siRNA_cy5_2_4\output.
Experiment: siRNA_cy5_2, Intensity Channels: ['ch1_int_corrected',
'ch2_int_corrected']
       y      x     sigma  particle  frame   ch1_int  ch1_bg_median  \
0  275.0  110.0  1.611111         0      0  204800.0          407.0
1  361.0  242.0  1.611111         1      0  215008.0          408.0
2  437.0  273.0  1.611111         2      0  139710.0          399.0
3  191.0  235.0  1.611111         3      0  244547.0          409.0
4  262.0  172.0  1.611111         4      0  138796.0          400.0

   ch1_int_corrected  ch2_int  ch2_bg_median  ch2_int_corrected
experiment
```

| | | | | | |
|---|---|---|---|---|---|
| 0 | 239.056782 | 142519 | 401.0 | 48.586751 | siRNA_cy5_2 |
| 1 | 270.258675 | 139639 | 401.0 | 39.501577 | siRNA_cy5_2 |
| 2 | 41.725552 | 138597 | 400.0 | 37.214511 | siRNA_cy5_2 |
| 3 | 362.441640 | 136819 | 400.0 | 31.605678 | siRNA_cy5_2 |
| 4 | 37.842271 | 134198 | 400.0 | 23.337539 | siRNA_cy5_2 |

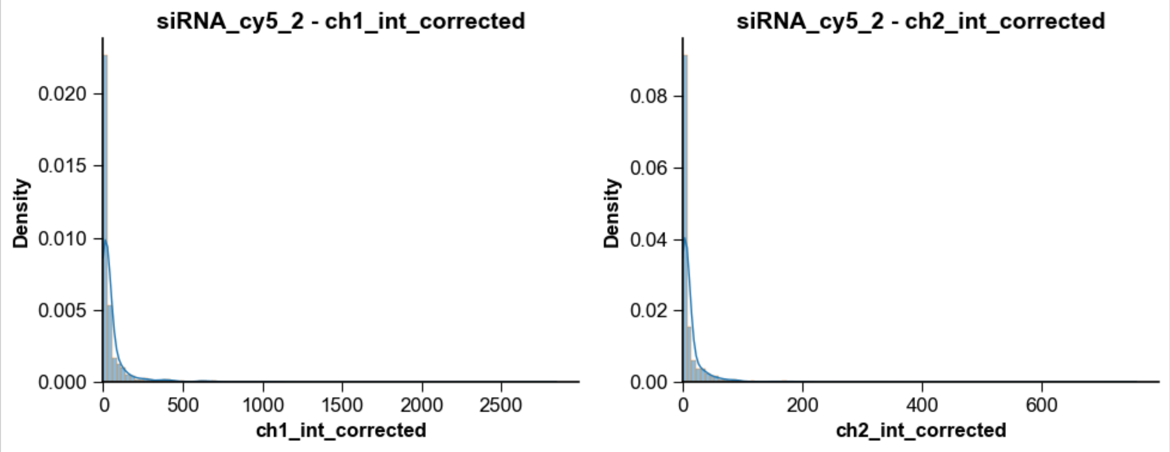


*Code snippet 4: MOSAIC automatically combines and visualizes the datasets from colocalization analysis upon reading the CSV files from an output folder.*

To determine the degree of colocalization, a gating strategy and relevant controls must be included for comparison.

### SI note 4 – Step-by-step user guide for MOSAIC Mode 2

In this example, we will analyze images of fluorescent liposomes undergoing bleaching to estimate the number of fluorophores per liposome with Mode 2 – temporal colocalization.

1. Import MOSAIC and load a dataset.
2. Configure the processing parameters.
3. Run the analysis.
4. Load the output CSV files and inspect the results.

#### Step 1: Import MOSAIC and load a dataset

We will use a set of functions similar to the functions presented in SI note 3 for mode 1. As the steps are similar, we will highlight a few additional options for time-series data. Here, we substitute the function used to load the data as time series imaging can be either a set of images or a single video-like file depending on the microscope settings at acquisition.

- Loading the data uses (`read_timeseries`) for timeseries data.
- In case of the acquisition being a single video with alternating laser excitation rather than channel dimensions, the `alternating` setting splits the even and odd-numbered frames of the image stack into separate channels.
- Preview of different timepoints (`frame`) of the image stack.

Consistent with the colocalization image mode, MOSAIC uses the parameters object to store the settings for the image analysis, and these can be edited in the same interactive application as for colocalization images.

Input:

```python
import mosaic
timeseries_stack = mosaic.oni.read_timeseries(timeseries_folder)
# Returns 5D array (P, T, C, Y, X)
print(timeseries_stack.shape)
mosaic.app.preview_image(timeseries_stack, frame=1)
```

Output:

```
(3, 500, 2, 684, 428)
UserWarning: Input image stack has 3 positions. Previewing the first
position only.
```

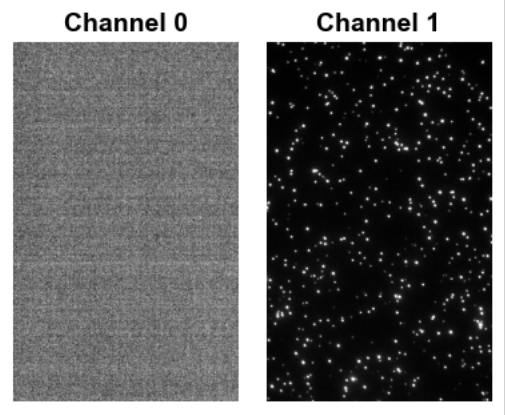


*Code snippet 5: Reading a sample dataset and previewing a frame of the time-series acquisition of liposomes photobleaching.*

#### Step 2: Configure the processing parameters

To set processing parameters for time-series analysis, the processing parameters are included in the same object type as for colocalization. Below, we demonstrate initialization of a parameter set which is then displayed in the interactive application output. Adjusting the sliders in the application will update the parameter object.

Input:

```
timeseries_parameters = mosaic.utils.ProcessingParameters(
    detection_channels=(1,),
    intensity_channels=(1,),
    manual_contrast=(300, 1200), # 300, 1200
    detection_sensitivity=8.1,
    sample_particles=[2, 4, 6, 8],
    alternating=False,
    )

mosaic.app.set_parameters(timeseries_stack, timeseries_parameters)
```

Output:

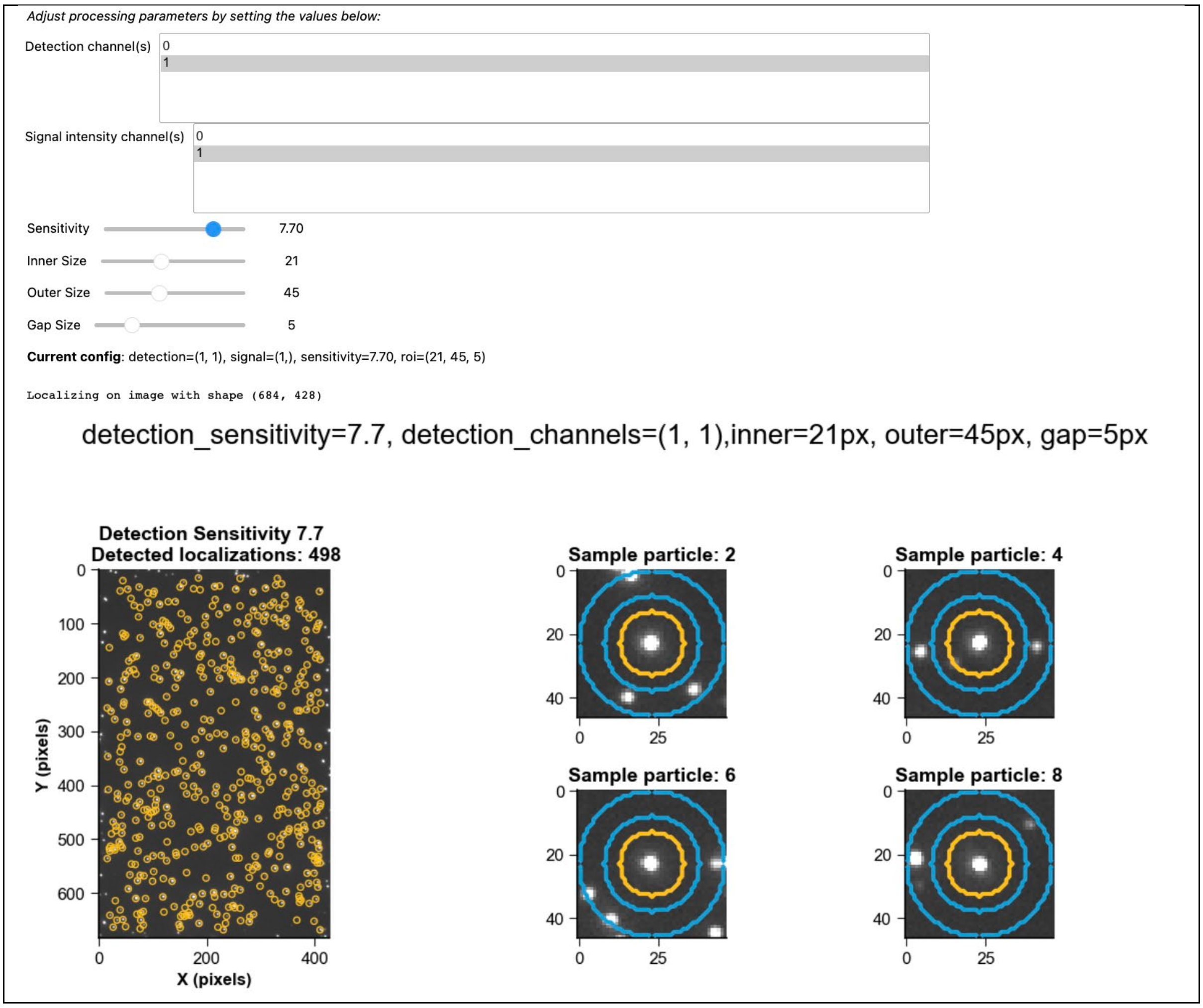


*Code snippet 6: Interactively setting parameters for time series image stacks follows the same setup as for mode 1.*

For time series imaging of particles, follow the same process of setting the detection and intensity integration parameters as described in SI note 3. Demonstrated in the code snippet above, the displayed image contrast can be set manually (manual_contrast) to the pixel intensity values which will also be included in the images produced upon processing.

#### Step 3: Run the analysis

While the detection method is the same, time series imaging can feature drift. To enable drift correction, we set the parameter to True as shown below. The default mean-multiplier used for determining the drift is set to 0.5 and is described in further detail in SI note 5.

```
timeseries_parameters_batch = mosaic.utils.ProcessingParameters(
    # Loading settings:
    alternating=False,
    # Spot settings:
    detection_channels=(1,),
    detection_sensitivity=8.1,
    intensity_channels=(1,),
    # Display settings:
    manual_contrast=(300, 1200),
```

```
    # Drift correction settings:
    mean_multiplier=0.5,
    drift_correction=True,
)

samples = ["Data\\TimeSeries
Bleaching\\20260706_20260706_liposome_5_fluorophores_bleaching_25p",
               "Data\\TimeSeries
Bleaching\\20260706_20260706_liposome_5_fluorophores_bleaching_24p"
               ]

for sample in samples:
    mosaic.utils.run_timeseries(input_folder=sample,
                                parameters=timeseries_parameters_batch)
```

```
Frame 499: 10 trajectories present.
Filling missing positions:   3%|▎         | 10/385 [00:00<00:04,
93.71it/s]
Filling missing positions:   6%|▌         | 22/385 [00:00<00:03,
104.52it/s]
Filling missing positions: 100%|██████████| 385/385 [00:03<00:00,
120.03it/s]
Localizing particles in time-series...
appending intensities...
```

*Code snippet 7: Processing of timeseries data with drift correction enabled on two datasets in a for loop. Progress bars and messages inform how far the processing is in producing the output CSV and PDF-files.*

Running the analysis with the `run_timeseries` function produces several output files;

- A CSV-file with the drift correction trajectories
- An OME-TIFF image file with the drift corrected videos
- A CSV file with the intensity and positions of the localizations
- A PDF file combining a preview of the individual traces and an image slice of the ROI in the middle frame of the video.
- A map showing the localizations and a set of sample particles with the ROI marked as a contour map.

#### Step 4: Load the output CSV files and inspect the results

When reading the localizations CSV containing the intensity trajectories produced in the previous step, MOSAIC will display the population mean intensity traces and deviation. For the liposomes photobleaching, the first bleaching condition with 25% laser power gives a high mean intensity of the detected spots with a steep decline in intensity. At 24% laser power, the liposomes bleach with a longer half-life and emit a weaker initial signal (see Figure in code snippet 8).

Input:

```
# Reading of the traces and analysis using mixture model fitting
```

```python
from mosaic import utils

locs25 = utils.read_timeseries_localizations(
"Data\\TimeSeries Bleaching\\20260706_20260706_liposome_5_fluorophores_bleaching_25p"
)
locs24 = utils.read_timeseries_localizations(
"Data\\TimeSeries Bleaching\\20260706_20260706_liposome_5_fluorophores_bleaching_24p"
)
```

Output:

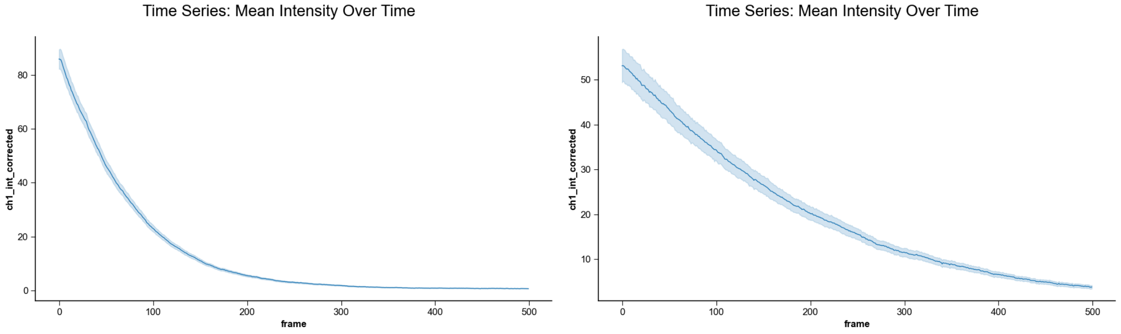


*Code snippet 8: Loading a time series dataset with MOSAIC gives the mean intensity trace of the dataset upon loading for quick and easy inspection.*

While these traces represent average measurements of all particles, the intensities are recorded per particle. This is useful for investigating photobleaching, leakage and related dynamic events collectively in a sample.

### SI note 5 – Step-by-step user guide for MOSAIC Mode 3

Following the same framework and implementation rationale, the third particle analysis method in MOSAIC tracks the particle displacement over time. Here, we demonstrate the functionality of MOSAIC on a recording of a bEnd.3 cell interacting with fluorescently labelled oligonucleotides.

1. Import MOSAIC and load a dataset.
2. Configure the processing parameters.
3. Run the analysis.
4. Load the output CSV files and inspect the results

Mode 3 uses the same workflow and similar functions as presented in SI note 3 and SI note 4 for colocalization and time series. However, a few differences are of importance for the demonstrated code here:

- Loading the data uses (`read_tracking`) for tracking data.
- In case of the acquisition being a single video with alternating laser excitation rather than channel dimensions, the `alternating` setting splits the even and odd-numbered frames of the image stack into separate channels.
- Preview of different timepoints (`frame`) of the image stack.

#### Step 1: Load and preview the data

Input:

```
paths = ["Data\\CellTracking\\bEnd.3 0xTHR 50nM 4xSeTau 1h_cell3.tif"]

image_stack = mosaic.oni.read_tracking(path=paths[0], alternating=True)
mosaic.app.preview_image(image_stack, frame=14)
```

Output:

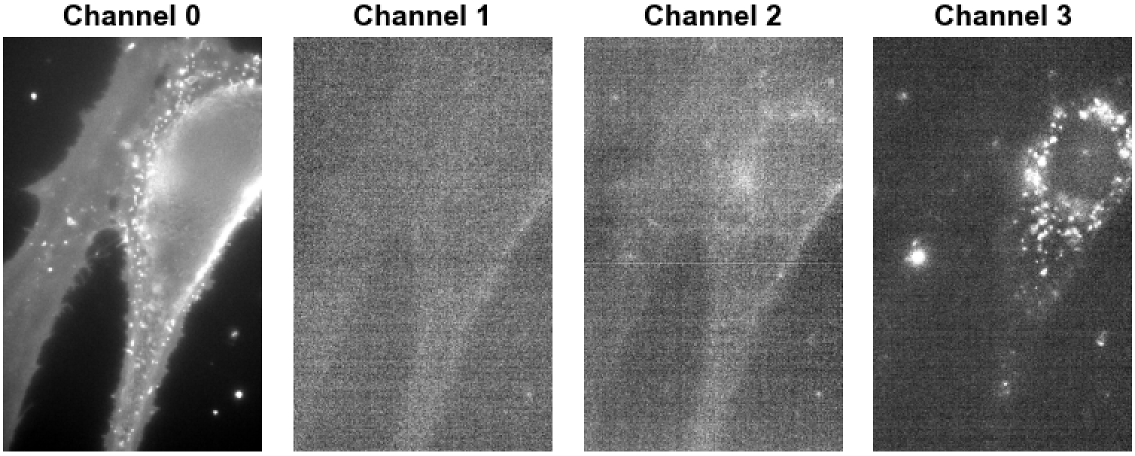


*Code snippet 9: Loading and previewing a tracking acquisition with MOSAIC shows four channels are available in the image stack. Channel 0 and 3 show the cell membrane and the fluorescently labelled oligo, respectively.*

Previewing the image stack (code snippet 9) shows that channel 0 is the cell membrane while channel 3 is the fluorescence from the labelled oligonucleotides.

#### Step 2: Configure the processing parameters

Setting parameters interactively proceeds using the same parameter object but since a different particle detection backend is used as described in SI note 2, a different interactive application is used. Specifically, for tracking the sensitivity is given by brightness above mean (value between 0.00 and 10.00) rather than the sensitivity value used for detection in Modes 1 and 2. This mean multiplier (`mean_multiplier`) is used to pass a brightness threshold to trackpy. The effect of this parameter is easily assessed using the interactive application shown with code snippet 10. If too few of the spots are recognized, decrease the value. Similarly, if too many spots are detected, increase the value to filter out weaker spots.

Input:

```
processing_parameters =
mosaic.utils.ProcessingParameters(image_mode="tracking",
                                  alternating=True,
                                  sample_particles = [14, 37, 60, 92],
                                  detection_channels=(3,),
                                  intensity_channels=(0, 3),
```

```
                                                          )

# Set the parameters in the app
mosaic.app.set_tracking_parameters(parameters=processing_parameters,
image_stack=image_stack)
```

Output:

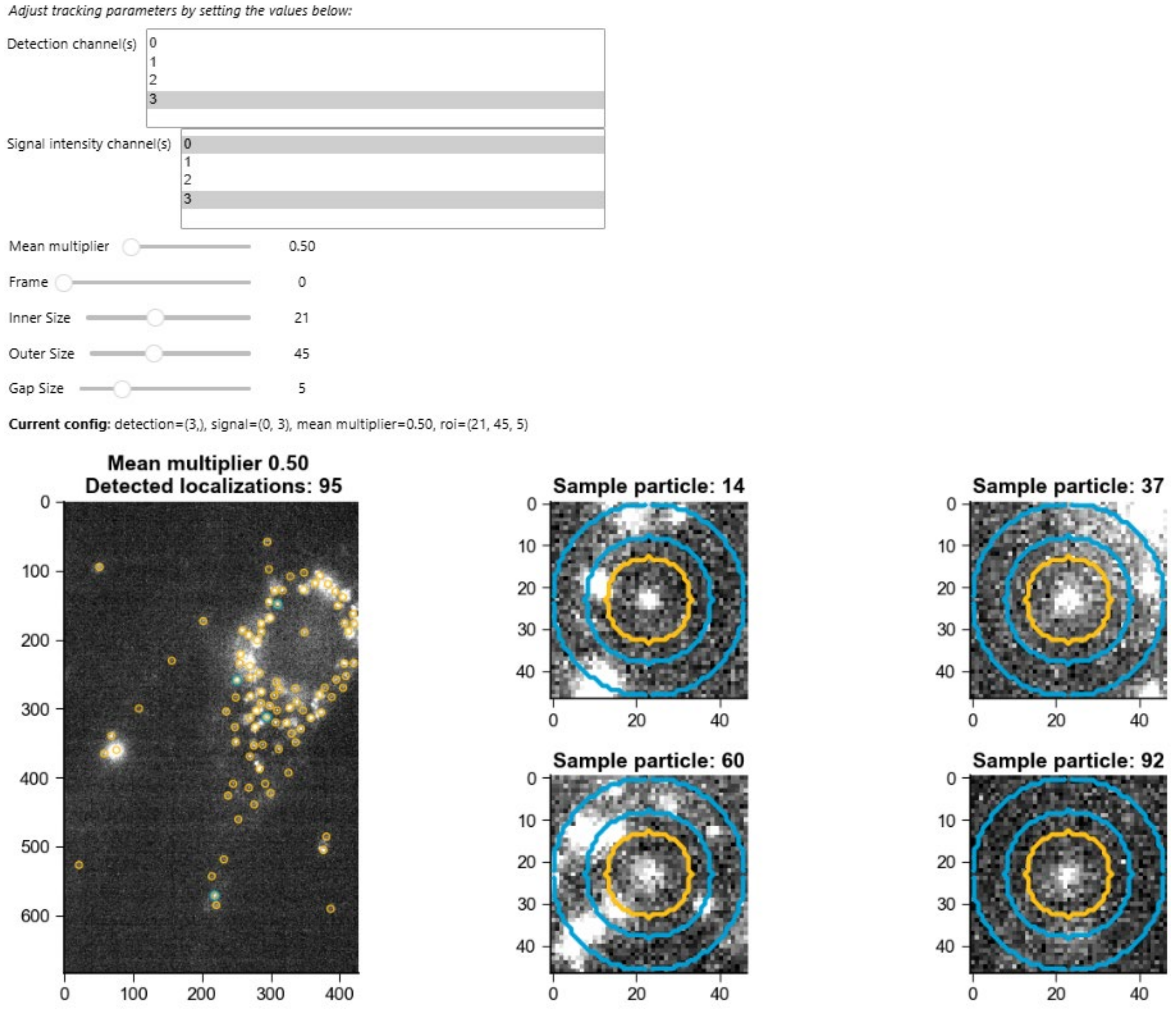


*Code snippet 10: Interactive adjustment of the detection sensitivity for tracking relies on a mean multiplier. The application for tracking also features a frame-selection slider.*

#### Step 3: Running the particle tracking and inspecting the results

Having set the parameters, the particles are tracked and connected based on the default values which can be modified using the parameter object exemplified in SI note 4 snippet 6 and 7.

This results in the following output from the code shown in snippet 11 but also a set of output files:

- Tracking parameter preview as PDF similar to the output of snippet 10.
- Parameter JSON
- CSV containing the particle data
- PDF with the trajectories overlaid on the source image as shown in snippet 11.

Input:

```python
# Run the tracking
tracking_results = mosaic.utils.run_tracking(
    paths[0],
    processing_parameters
)
```

Output:

```
Frame 912: 4 trajectories present.
Tracking:  43%|████▎     | 3/7 [00:16<00:27,  6.80s/stage, Extracting intensities]
Detected 535 unique particles across 829 frames.
Tracking:  86%|████████▌ | 6/7 [00:32<00:04,  4.65s/stage, Saving tracking parameter plot]
```

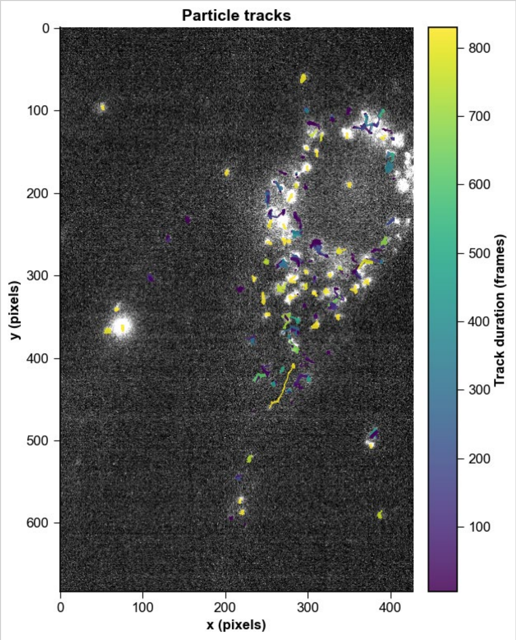


*Code snippet 11: Running the tracking function outputs a frame of the video with the particle trajectories as an overlay.*

### SI note 6 – Extended functionality in MOSAIC

Now that the image data has been analyzed for detection of localizations, traces and trajectories, these data can be analyzed further to get inferential statistics and biophysical connections. Lastly, the separation between image analysis and feature analysis provides the flexibility to perform different inferential analyses depending on the experimental setup.

#### Mode 1: Intensity colocalization

Colocalization mode to some degree resembles the data of flow cytometry and the determination of double positive particles requires a similar thresholding approach or gating strategy. Given a set of control particles and a set of particles with fluorescence colocalizing, the number of positive particles can be estimated by the mean and variance from the negative sample as the noise is expected to exhibit a gaussian distribution around zero. The tolerance for false positives is then set based on the negative population. Code examples for this analysis are available in the MOSAIC online repository (https://github.com/Malle-Lab/MOSAIC).

#### Mode 2: State classification from intensity traces

Intensity traces following fluorescence over time were analyzed using machine learning classification approaches available in the MOSAIC online repository. This includes the usage of Gaussian Mixture Models to estimate whether an intensity trace has a component around zero corresponding to noise which could indicate either leakage, bleaching, or lysis/rupture of the vesicle. A similar machine learning approach is the Hidden Markov Model to identify different fluorescence states. The transition probabilities elucidate the degree to which the fluorescent states estimated are also reversible or irreversible. This approach is exemplified for fitting a stepwise decrease in fluorescence intensity indicating the bleaching of single fluorophores at the ROI.

#### Mode 3: Calculation of biophysical characteristics of trajectories

MOSAIC includes the calculation of trajectory features and visualization of these characteristics. Following the implementation rationale described in SI note 2, the main parameters are stored in an object which is exported alongside the other export files. See code snippet 11 for examples of provided feature analyzis and plotting of biophysical parameters.

Input:

```
feature_parameters =
mosaic.utils.TrackingAnalysisParameters(tracking_time=processing_parameters.
frame_interval)

msd, features, feature_plot =
mosaic.utils.feature_analysis(tracking_results, feature_parameters,
output_location="Data\\CellTracking")
```

Output:

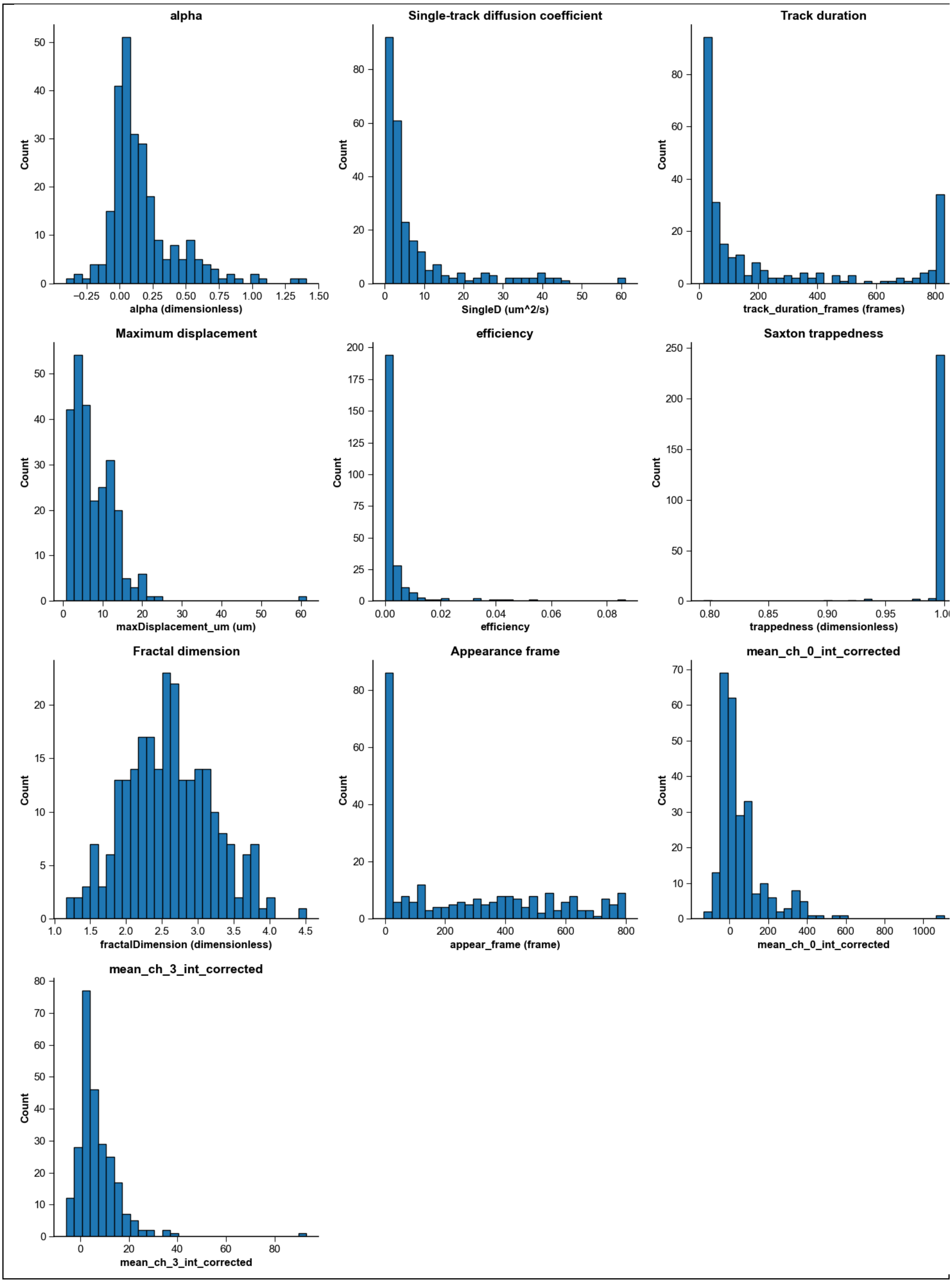


*Code snippet 11: Running feature analysis of particle trajectories automatically outputs histograms of the different particle trajectory derivative characteristics.*

### SI note 7 – Mode 3: Computation of the features and biophysical interpretation

#### Computation of the features

To provide a generalizable yet informative characterization of single-particle tracking (SPT) data, Mode 3 extracts a set of biophysical features that describe individual particle trajectories and their dynamic behavior. Given a set of trajectories, represented by their spatial coordinates (x, y) and corresponding time points (t), together with the temporal resolution of the measurements, we calculated eight intuitive features. These features, adapted from previously published studies, are described below[3-7].

| FEATURE NAME | DESCRIPTION |
| --- | --- |
| **Alpha** | MSD power law scaling coefficient(<1 for subdiffusive and >1 for superdiffusive) |
| **Single_D** | Diffusion constant |
| **Maximum Displacement** | Distance between the two points furthest away from each other |
| **Fractal Dimension** | Space-filling-ness of the trajectory |
| **Efficiency** | Linearity of the trajectory |
| **Trappedness** | Estimates whether the walker is trapped (≈ 0.5 for Brownian motion) |
| **Track Duration** | Duration of track in s |
| **Mean Particle Intensity** | Mean fluorescence intensity of tracked particle |

#### Mean-squared displacement

For each trajectory, the mean-squared displacement (MSD) was calculated from the two-dimensional coordinates using the actual frame numbers. For each integer frame lag $\Delta f$, only pairs of observations separated by exactly $\Delta f$ frames were included. The MSD was calculated as:

$$\mathrm{MSD}(\Delta f) = \frac{1}{N_{\Delta f}} \sum_{i=1}^{N_{\Delta f}} \left[ \left( x_{i+\Delta f} - x_i \right)^2 + \left( y_{i+\Delta f} - y_i \right)^2 \right]$$

Here, $N_{\Delta f}$ is the number of valid observation pairs at frame lag $\Delta f$. Frame lags were converted to elapsed time using $t = \Delta f \times \Delta t_{\text{frame}}$.

#### Anomalous-diffusion exponent

The mean-squared displacement (MSD) was calculated for each trajectory and fitted to a power-law model, $MSD(t) = Dt^{\alpha}$, by unweighted linear regression in log–log space. The fitted exponent $\alpha$ describes the scaling of MSD with time: $\alpha = 1$ is consistent with Brownian motion, $\alpha < 1$ with subdiffution, and $\alpha > 1$ with superdiffusion[5].

#### Single-track diffusion coefficient

The single-track diffusion coefficient (SingleD) was estimated from individual frame-to-frame displacements using the analytical maximum-likelihood estimator for independent two-dimensional Brownian increments with known time intervals:

$$\widehat{D} = \frac{1}{4N} \sum_{i=1}^{N} \frac{r_i^2}{\Delta t_i}$$

Here, $r_i$ is the two-dimensional step length and follows: $r_i^2 = (x_{i+1} - x_i)^2 + (y_{i+1} - y_i)^2$, N is the number of valid steps, and $\Delta t_i$ is the elapsed time associated with that step. Steps were retained only when the step length and time interval were finite, $r_i \geq 0$, and $\Delta t_i > 0$. At least two valid steps were required.

#### Maximum pairwise displacement

The maximum pairwise displacement is calculated from all pairs of finite positions. Describing the distance between the two point furthest away from each other in a trajectory:

$$d = \sqrt{\max_{i,j}\left[\left(x_i - x_j\right)^2 + \left(y_i - y_j\right)^2\right]}$$

#### Fractal dimension

The fractal dimension was calculated using the Katz-type estimator[4]. The total path length L is the sum of the Euclidean distances between consecutive positions, and d is the maximum pairwise distance, while $N_p$ is the number of observed trajectory positions:

$$D_f = \frac{\ln\left(N_p\right)}{\ln\left(N_p d L^{-1}\right)}$$

The fractal dimension is around 1 for straight trajectories (ie. ballistic motion), around 2 for normal diffusion and larger than 2 for subdiffusion (i.e., confinement)[4].

#### Trajectory efficiency

Trajectory efficiency was calculated as the squared end-to-end displacement divided by the number of steps multiplied by the sum of squared consecutive-step lengths[6]:

$$\text{Efficiency} = \frac{(x_N - x_1)^2 + (y_N - y_1)^2}{\left(N_p - 1\right) \sum_{i=1}^{N_p - 1} [(x_{i+1} - x_i)^2 + (y_{i+1} - y_i)^2]}$$

Here, $N_p$ is the number of observed positions. The numerator is the squared displacement between the first and last positions, and the summation in the denominator is the sum of squared consecutive-step lengths. The function returns an unavailable value for trajectories with fewer than two positions or when the denominator is non-positive. This code-specific definition should not be conflated with the conventional net-displacement-to-total-path-length ratio.

#### Trappedness

Trappedness was calculated using the Saxton confinement-probability expression implemented in the code, where the “log” notation in the original paper describes log10 [3].

$$\log(P) = 0.2048 - 2.5117\left(\frac{\mathrm{Dt}}{\mathrm{R}^2}\right)$$

If this probability deviates significantly from 1, it becomes more likely that the particle might be trapped. Therefore, the feature computed as $1 - P$ becomes a measure of the trappedness of the particle

$$T = 1 - 10^{\left(0.2048-2.5117(Dt/R^2\right)}$$

Here D is calculated from the single-track diffusion coefficient, total observation time, while the confinement radius is calculated as:

$$R = \frac{\sqrt{d^2max}}{2}$$

Here, $d^2max$ is the maximum squared pairwise distance between trajectory positions, and t is the total observation time.

#### References


(1) Kučerka, N.; Nagle, J. F.; Sachs, J. N.; Feller, S. E.; Pencer, J.; Jackson, A.; Katsaras, J. Lipid Bilayer Structure Determined by the Simultaneous Analysis of Neutron and X-Ray Scattering Data. *Biophysical Journal* **2008**, *95* (5), 2356–2367. DOI: https://doi.org/10.1529/biophysj.108.132662.

(2) Allan, D. B.; Caswell, T.; Keim, N. C.; van der Wel, C. M.; Verweij, R. W. *soft-matter/trackpy: v0.6.1*; Zenodo, 2023. DOI: 10.5281/zenodo.7670439.

(3) Saxton, M. J. Lateral diffusion in an archipelago. Single-particle diffusion. *Biophysical Journal* **1993**, *64* (6), 1766–1780. DOI: 10.1016/S0006-3495(93)81548-0 (accessed 2026/10/13).

(4) Katz, M. J.; George, E. B. Fractals and the analysis of growth paths. *Bulletin of Mathematical Biology* **1985**, *47* (2), 273–286. DOI: https://doi.org/10.1016/S0092-8240(85)90053-9.

(5) Ernst, D.; Köhler, J. Measuring a diffusion coefficient by single-particle tracking: statistical analysis of experimental mean squared displacement curves. *Physical Chemistry Chemical Physics* **2013**, *15* (3), 845–849. DOI: 10.1039/c2cp43433d (accessed 12/3/2026).

(6) Kowalek, P.; Loch-Olszewska, H.; Szwabiński, J. Classification of diffusion modes in single-particle tracking data: Feature-based versus deep-learning approach. *Physical Review E* **2019**, *100* (3), 032410. DOI: 10.1103/PhysRevE.100.032410.

(7) Pinholt, H. D.; Bohr, S. S.-R.; Iversen, J. F.; Boomsma, W.; Hatzakis, N. S. Single-particle diffusional fingerprinting: A machine-learning framework for quantitative analysis of heterogeneous diffusion. *Proceedings of the National Academy of Sciences* **2021**, *118* (31), e2104624118. DOI: doi:10.1073/pnas.2104624118.
